# Cardiomyocyte-specific loss of function for βPIX results in the mislocalization of ILK and dilated cardiomyopathy

**DOI:** 10.64898/2026.11.30.770325

**Authors:** Luke J. Shoemaker, Nasab Ghazal, Goutham K. Kommini, Kalpana Makhijani, Tiara Kalan, Hiroshi Qadota, Krishna Moorthi Bhat, Jennifer Q. Kwong, Guy M. Benian

**Affiliations:** Graduate Program in Biochemistry, Cell and Developmental Biology; Graduate Division of Biological and Biomedical Sciences, Emory University, Atlanta, GA, USA; Division of Pediatric Cardiology, Department of Pediatrics, Emory University, Atlanta, GA, USA; Department of Pathology, Emory University, Atlanta, GA, USA; Department of Biomedical Engineering, Heersink School of Medicine, School of Engineering, University of Alabma at Birmingham, Birmingham, AL, USA; Department of Biology, University of Tampa, Tampa, FL, USA; Department of Cell Biology, Emory University, Atlanta, GA, USA

**Keywords:** βPIX, integrin adhesion complexes, cardiomyopathy, costameres

## Abstract

Deficiency of the *C. elegans* gene *pix-1* results in reduced assembly of integrin-associated complexes (IAC) in muscle. PIX-1 is a Rac GEF that activates Rac and thereby activates the protein kinase PAK. Orthologous proteins in Drosophila and mice are dPIX and βPIX. Because mutations in some IAC components result in cardiomyopathy, we postulated that loss of function of dPIX and βPIX might result in cardiomyopathy. RNAi-mediated knockdown of dPIX in the fly heart resulted in dilated cardiomyopathy. In the mouse heart, βPIX localizes to intercalated disks and costameres, structures known to contain IACs in cardiomyocytes. Cardiomyocyte-specific βPIX knockout mice develop dilated cardiomyopathy by 8 months and die between 8 and 11 months. At 8 months, these mice have intercalated disks with increased waviness. No differences in IAC protein levels were detected; however, integrin-linked kinase (ILK) shows less localization to costameres as early as 2 months. Transcriptomic profiling revealed fibrosis and extracellular matrix remodeling that intensified with age that was confirmed by histology. Our results indicate that PIX has an important conserved role in the heart.

## INTRODUCTION

Costameres are striated muscle-specific integrin adhesion complexes (IACs) that anchor the muscle cell to the extracellular matrix (ECM) and help transmit the force of muscle contraction to the outside of the cell^1,2^. IACs consist of the transmembrane heterodimeric protein integrin and more than 200 different proteins both in the ECM and especially intracellularly^3,4^. Although much is known about their composition, it is not yet known what regulates the assembly and turnover over of costameres.

Previously, we exploited the conservation of muscle structure/function and the power of genetics in *C. elegans* to gain new insight into muscle assembly, maintenance, aging and regulation^5^. *C. elegans* striated muscle is like both human skeletal and cardiac muscle and has IACs at three locations: the bases of sarcomeric M-lines and dense bodies (Z-disks), and at muscle cell boundaries (MCBs). We have reported that assembly of IACs at MCBs requires the PIX signaling pathway^6^. This was the first demonstration that the PIX pathway has an important function in the muscle of any animal. PIX proteins act as Guanine Nucleotide Exchange Factors (GEFs) to promote exchange of GDP with GTP thereby activating the small GTPases, Rac and Cdc42. We reported that *pix-1* mutants have reduced levels of GTP-bound(active) Rac in *C. elegans* muscle^6^. Activated (GTP bound) Rac binds to and activates PAK family protein kinases. Rho family GTPases (Rho, Rac, Cdc42) cycle between active (GTP bound) and inactive (GDP bound) forms. In the PIX pathway, activation occurs by PIX, and inactivation is likely to occur via so called GTPase-activating proteins (GAPs), which promote the hydrolysis of GTP to GDP. We reported the first RacGAP for the PIX pathway in any organism or cell type, called RRC-1^7^. Loss of function of *rrc-1* results in reduced localization of IACs to the MCB, disorganization of M-lines and dense bodies, disorganization of sarcomeres, and reduced whole animal locomotion. Multiple lines of evidence suggest that RRC-1 is part of the PIX pathway. Both PIX-1 and RRC-1 are localized at MCBs, M-lines and dense bodies^7^. Most recently, we have identified a genetic enhancer of the *pix-1* phenotype, loss of function in the single gene *ipmk-1*, which encodes inositol phosphate multikinase, revealing the role for phosphoinositides in IAC assembly in muscle^8^.

Cardiomyopathy (CM) is a leading cause of heart failure worldwide and representing the most common indication for cardiac transplantation^9^. Major types of human inherited cardiomyopathies include, hypertrophic (HCM), dilated (DCM), and arrhythmogenic right ventricular (ARVCM)^10^. These are mostly monogenic disorders with autosomal dominant inheritance with incomplete penetrance and variable expressivity. For DCM nearly all known mutations are in genes encoding sarcomeric proteins. However, although clinical genetic labs screen suspected CM patients for mutations in about 50 genes, mutations can be found in only half of the cases ^11,12,13^. This suggests that there are still more cardiomyopathy genes that need to be identified either as rare new monogenic mutations, or ones that lead to CM when combined with mutations in one or more currently known genes, even as trans-heterozygotes.

Mutations in genes encoding costameric IAC components, including integrin α7, vinculin, α-actinin-2, FHL2, and ILK, cause human cardiomyopathy, directly linking the IAC biology characterized in *C. elegans* to cardiac disease^14,15,16,17^. In the mouse, cardiac-specific knock outs of ILK and kindlin-2, and double knockout for PINCH1 and PINCH2, also result in cardiomyopathy^18–20^. We hypothesized that human orthologs of nematode proteins that are members of the PIX pathway (PIX-1, the scaffolding protein GIT-1, PAK-1, Rac and RRC-1) are candidates for new cardiomyopathy-causing genes. PIX proteins are highly conserved, and PIX-1 orthologs in Drosophila and mouse are dPix1 and βPIX^6^, respectively. Because global knockout (KO) of βPIX in the mouse is lethal by embryonic day 8.5^21^, this mouse model cannot be used to study a possible role of βPIX in the mature heart.

We sought to determine if cardiac-specific KO of the Drosophila ortholog, dPix1 has any cardiac phenotypes. RNAi-mediated knockdown of this gene specifically in the fly heart resulted in a dilated cardiomyopthay. With this information, we knocked out the mouse βPIX gene specifically in cardiomyocytes. We find that cardiomyocyte-specific βPIX knockout mice display dilated cardiomyopathy by 8 months of age and die between 8 and 11 months of age. βPIX localizes to costameres, intercalated disks (IDs) and Z-disks, all structures known to have IACs. In addition, the mouse/human ortholog of the RacGAP RRC-1, ARHGAP32, localizes to these same IAC structures. At 8 months of age cardiomyocyte-specific βPIX knockout hearts display IDs with abnormal morphology. The levels of various IAC mRNAs and proteins are unchanged in cardiomyocyte-specific βPIX knockout hearts at 2 and 8 months of age as compared to control hearts. As early as 2 months of age, before the onset of cardiomyopathy, although vinculin is well-localized to costameres, ILK is diffuse and de-localized from costameres.

## RESULTS

### βPIX domain architecture and its catalytic sites are conserved across species

βPIX domain architecture and its catalytic sites are conserved from *Caenorhabditis elegans* to Homo sapiens. To compare the evolutionary trajectory of βPIX and predict functional similarities between the PIX pathway in different organisms, we ran a sequence homology analysis on the canonical sequences of all four species (*C. elegans*, Drosophila melanogaster, Mus musculus, and Homo sapiens)^22^ and identified the C-terminal GIT-binding coiled-coil with EMBOSS pepcoil^23,24^. All four proteins share the same core domain organization, an SH3 domain, a catalytic RhoGEF (Dbl-homology, DH) domain, a pleckstrin-homology (PH) domain, and a C-terminal GIT-binding coiled-coil, arranged in the same order, with the calponin-homology (CH) domain present only in the vertebrates (Fig. 1A). Whole-protein identity declines with evolutionary distance (human to mouse 93%, human to fly 39%, human to worm 28%) (Fig. 1B), but the individual functional modules are far better conserved than the protein as a whole. The SH3 and RhoGEF domains, which mediate PAK binding and Rac1/Cdc42 activation respectively, are the most conserved: even the worm ortholog retains 53% (SH3) and 32% (RhoGEF/DH) identity to human (Fig. 1C). The C-terminal coiled-coil is identical between human and mouse (100%) but the least conserved module across the vertebrate to invertebrate split (27% to 38% respective identity to human) (Fig. 1C). These results show that the βPIX signaling module, GEF activity toward Rho-family GTPases coupled to PAK and GIT interaction motifs, is conserved across roughly 600 million years of evolution, supporting the fly and mouse as an appropriate models for βPIX function in the human cardiomyocyte.

**Figure 1.**
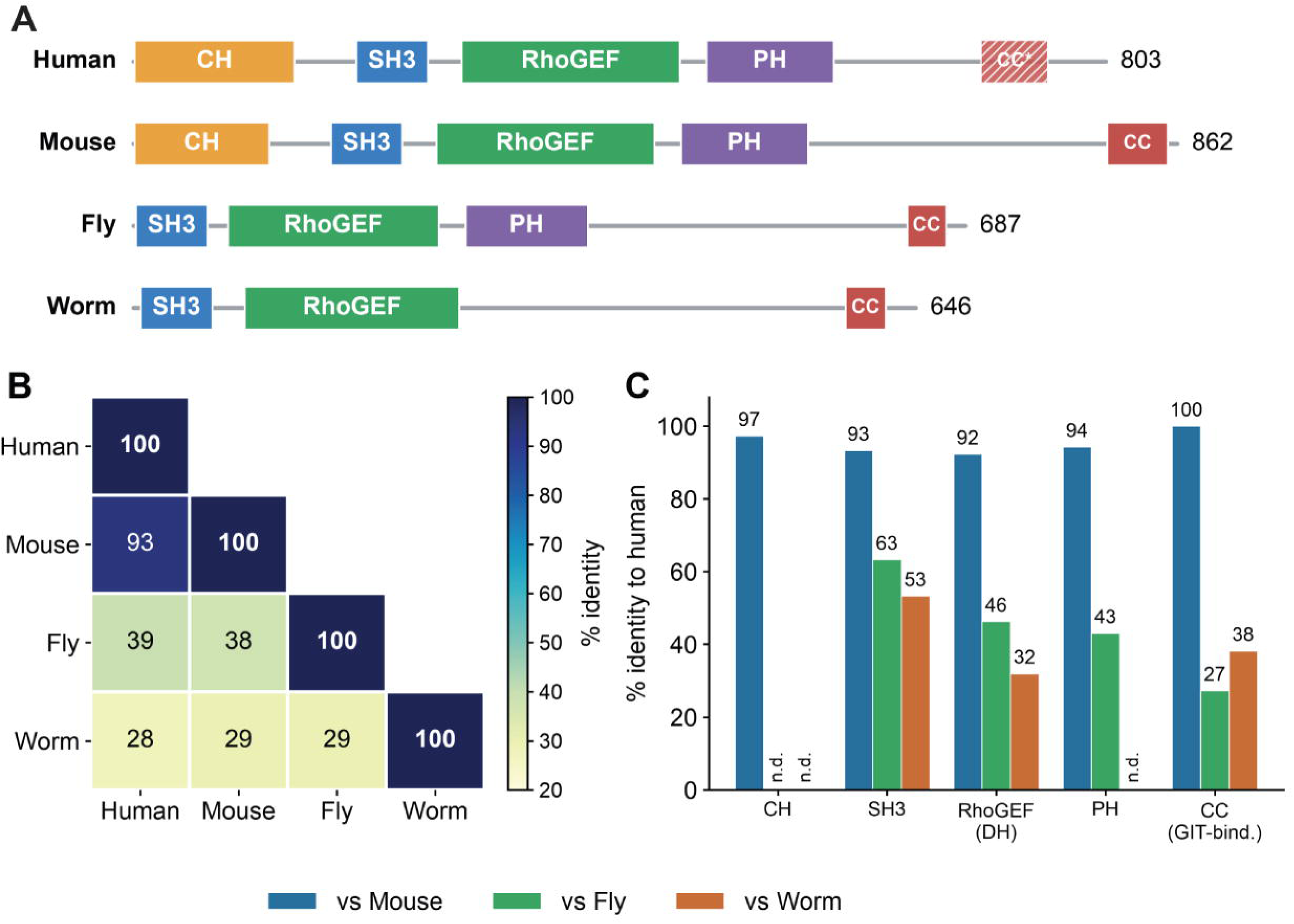
βPIX (ARHGEF7) domain architecture and sequence homology are conserved across *Caenorhabditis elegans*, Drosophila melanogaster, Mus musculus, and Homo sapiens. (A) Domain architecture of βPIX orthologs drawn to scale (human ARHGEF7, UniProt Q14155, 803 aa; mouse Arhgef7, Q9ES28, 862 aa; Drosophila RtGEF/dPIX, Q9VIN1, 687 aa; C. elegans pix-1, Q21430, 646 aa). Domains: calponin-homology (CH), SH3, RhoGEF (Dbl-homology, DH), pleckstrin-homology (PH), and the C-terminal GIT-binding coiled-coil (CC). Domain boundaries are from UniProt; coiled-coils were identified by EMBOSS pepcoil (Lupas COILS). The CH domain is restricted to vertebrates. The human CC (asterisk) is present in ARHGEF7 isoforms 1 and 5 but spliced out of the displayed canonical isoform. (B) Global pairwise amino-acid identity between full-length orthologs (MAFFT L-INS-i alignment). (C) Per-domain amino-acid identity relative to human for each domain; n.d., domain not present/not detected in that species (CH absent in fly and worm; PH not detected in worm).

### RNAi-mediated knockdown of Drosophila dPix1 results in dilated cardiomyopathy

Given the significant conservation of the PIX proteins across species, we sought to determine the loss of function effects of dPix1 gene in Drosophila. The adult Drosophila heart, also known as the dorsal vessel, is a linear tube with a conical chamber located along the dorsal side in the first abdominal segment (Fig. 2A). This tube has two half-donut-shaped cells with circumferential contractile fibers^25,26^. The Drosophila adult heart has also become a popular model to study human cardiomyopathies^27–29^. We used a cardiac cell specific driver tinC-GAL4 to examine the consequence of expressing dPix1 RNAi to silence the gene expression specifically in heart cells of the fruit fly. The following crosses were set up to obtain flies with heart specific knockdown of dPix: tinC-GFP; tinC-GAL4 crossed to dPix RNAi and tinC-GFP. As a control, tinC-GAL4 was crossed to Canton S. The flies with heart specific silencing of the dPix gene were viable. The tinC-GFP reporter also allowed us to visualize the heart through the intact fly. Therefore, we imaged the tinC-GFP labeled heart of 2-3 week old adult flies with dPix knockdown and tinC-GFP/+; tinC-GAL4/+ control flies using a fluorescent stereomicroscope. We used female flies for the tinC-GFP imaging since there is less pigmentation in the terminal abdominal segments than in male flies allowing better visualization of GFP through the fly cuticle. The flies with dPix knockdown showed an increase in the width of dorsal vessel (Fig. 2B, C). The average measured width of heart tube in A2 segment in the control was 60 mm whereas in flies with heart-specific dPix knowndown, it was 80 mm (Fig. 2C), suggesting a dilated heart phenotype or dilated cardiomyopathy.

**Fig. 2:**
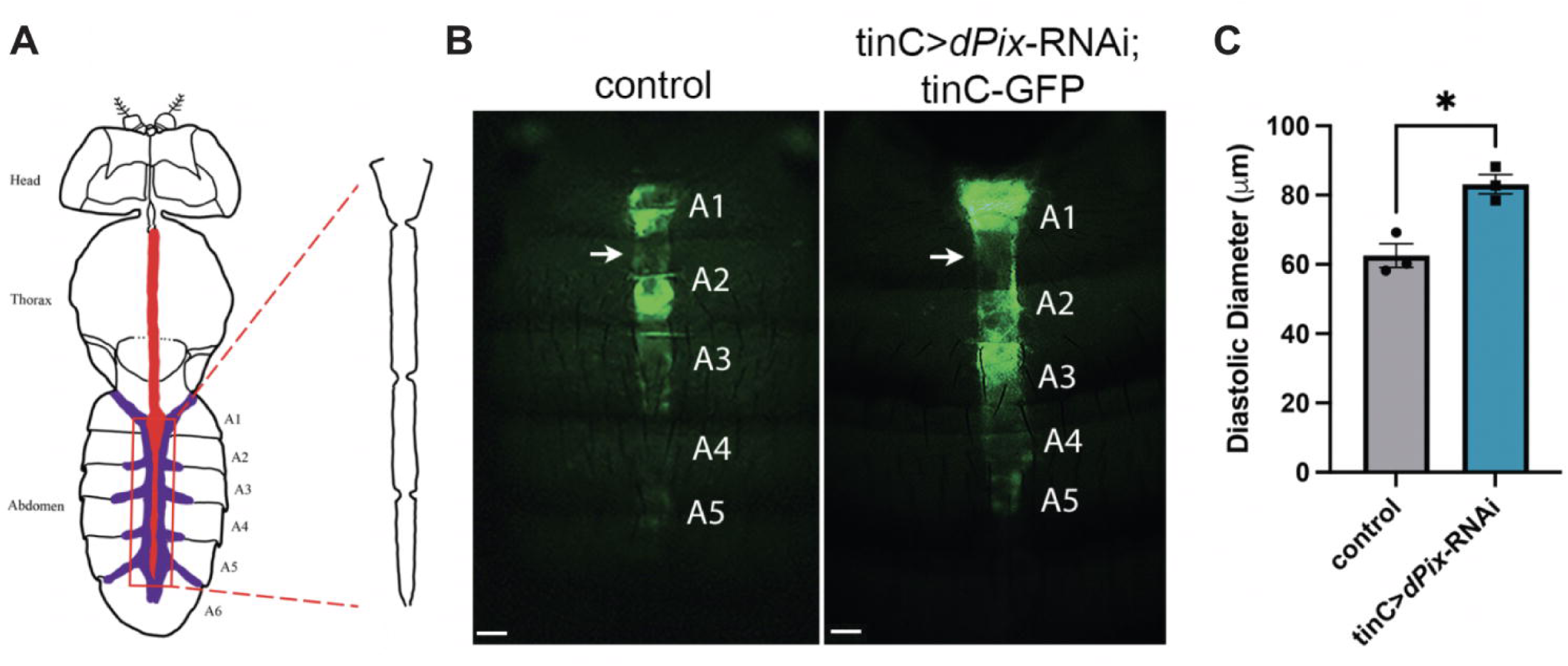
Dilated cardiac tube in the adult fly heart with the knockdown of dPix specifically in the heart. **(A)** Diagram of an adult fly with its dorsal heart tube; B: Control and dPix-RNAi adult fly heart illuminated with GFP showing dilated cardiac tube with the knock down of dPix specifically in the heart using the tinman Cardiac (tinC) specific driver; C: Histogram showing the dilated cardiac tube with dPix-RNAi. Welch’s unpaired t-test was used to test for statistical significance * is p<0.05.

### βPIX and ARHGAP32 localize to costameres, Z-discs, and intercalated discs in murine cardiomyocytes

In *C. elegans* muscle, PIX-1 localizes to all of the integrin adhesion complex (IAC) sites, including the dense body, the M-line, and the muscle cell boundary (MCB)^6^. We wondered if βPIX, was similarly localized to structures in cardiomyocytes known to contain IACs. We performed confocal imaging of adult mouse heart sections immunostained with antibodies to βPIX. As shown in Fig. 3A-C, βPIX is localized to costameres, Z-discs, and intercalated discs, based on co-colocalization (graphically represented in Fig. 3 G, I) with antibodies known to localize to these sites (vinculin, α-actinin, and N-cadherin, respectively). In addition, βPIX showed strong expression in the vascular endothelium (Supp. Fig. 1). Thus, βPIX localizes to IAC-containing structures (costameres and intercalated discs) in mouse cardiomyocytes similar to PIX-1 localizing to IAC-containing structures in *C. elegans* muscle, underscoring the utility of *C. elegans* as a model system for identifying disease-relevant cardiac adhesion complex components.

**Figure 3:**
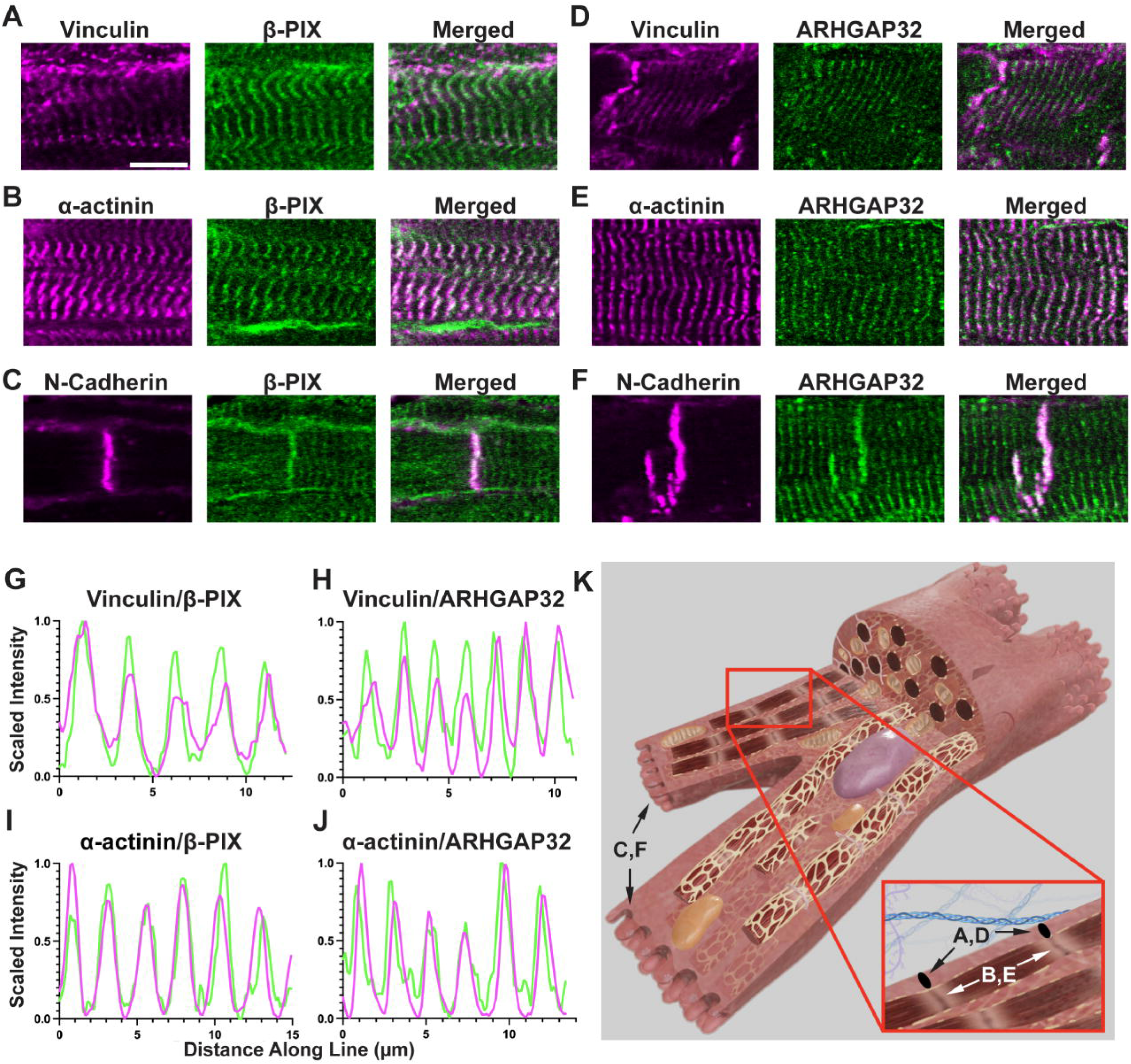
βPIX and ARHGAP32 localize to costameres, intercalated disc and Z-disks in cardiomyocytes of the adult mouse heart. Representative immunofluorescence images of adult murine myocardium. (A–C) βPIX (green) co-stained with (A) vinculin at costameres, (B) α-actinin at the Z-disc, and (C) N-cadherin at the intercalated disc (all markers magenta). (D–F) ARHGAP32 (green) co-stained with the same markers in the same order: (D) vinculin, (E) α-actinin, (F) N-cadherin. White arrows indicate examples of co-localized signal. Scale bars, 10 µm. (G–J) Fluorescence intensity profiles along a single representative line scan for each pair, taken from the same regions shown in A–F, grouped by marker: (G) vinculin/βPIX and (H) vinculin/ARHGAP32; (I) α-actinin/βPIX and (J) α-actinin/ARHGAP32. Lines were drawn along the long axis of the cell so that the line crosses the striations transversely. For the vinculin pairs, cells were imaged in a confocal plane grazing the top or bottom surface so that costameric stripes appear en face and in register with the Z-discs. Each channel is min–max scaled to its own range (scaled intensity, 0–1) so that peak register can be assessed independently of channel brightness. Colors as in A–F: signal green, marker magenta. In every pair the βPIX/ARHGAP32 peaks coincide with the marker striations, with the intervening (interstripe/M-band) region depleted. (K) Schematic of a branched cardiomyocyte indicating the structures in which localization was observed (adapted from <u>Catalog.voka.io</u>): costamere (A, D), Z-disc (B, E), intercalated disc (C, F).

ARHGAP32 and ARHGAP33 are the mammalian orthologs of nematode RRC-1^7^. GTPase-activating proteins (GAPs) stimulate the intrinsic GTPase activity of Rho family proteins, accelerating GTP hydrolysis to GDP and thereby inactivating the GTPase. Using commercially available antibodies to ARHGAP32, we found that ARHGAP32, localizes to the same sites as βPIX--costameres, Z-discs, and intercalated disks. This localization was demonstrated by co-staining with established markers for each structure: vinculin for the costamere (Fig. 3D, H), α-actinin for the Z-disc (Fig. 3E, J), and N-cadherin for the intercalated disc (Fig. 3F).

The localization of ARHGAP32 and βPIX at costameres and intercalated discs suggests that both GEF and GAP activities are important at cardiac IAC structures, consistent with tight spatiotemporal regulation of Rho GTPase cycling at these sites. Whether loss of function of ARHGAP32 results in a defect at cardiac IAC structures similar to loss of function of RRC-1 in worm muscle is an important open question^7^.

### Cardiomyocyte-specific deletion of βPIX results in dilated cardiomyopathy, perturbed muscle ultrastructure and premature mortality by 8-months in mice

The cardiomyocyte-specific βPIX knockout (βPIX fl/flxCre) was generated by crossing βPIX loxP targeted mice (βPIX fl/fl control mice), in which exon 6 is flanked by loxP sites, with mice expressing Cre recombinase under the control of the cardiomyocyte specific α-myosin heavy chain promoter (Fig. 4A). βPIX deletion was confirmed by Western blot on extracts of isolated cardiomyocytes using a commercially available βPIX antibody (Fig. 4B) and further validated by immunohistochemistry with an anti-βPIX antibody that we generated to the exon 6-encoded peptide. This revealed striated staining in βPIX fl/fl controls and the absence of this staining, in βPIX fl/flxCre cardiomyocytes (Fig. 4C; Supplementary Fig. 2). Confocal imaging also demonstrated vascular expression of βPIX was preserved in βPIX fl/flxCre mice. Additionally, tissue sections stained with H&E (Fig. 4D) and Picrosirius Red (Fig. 4E) revealed no difference in inflammation or fibrosis between βPIX fl/fl control and βPIX fl/fl×Cre hearts at 2 months of age.

**Figure 4:**
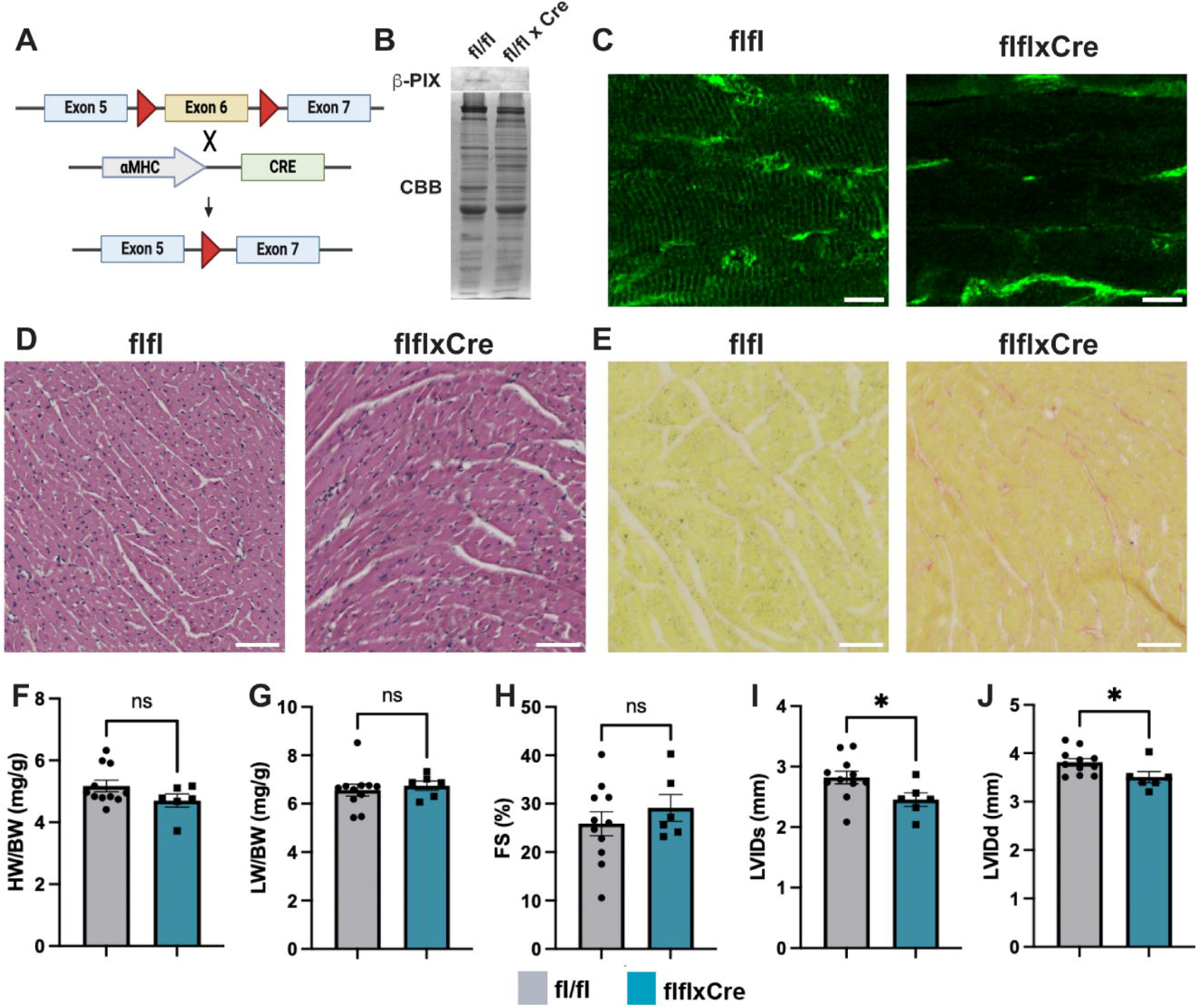
At two-months of age βPIX fl/flxCre mice show mild remodeling with preserved function. (A) Schematic of the cardiomyocyte-specific βPIX knockout: loxP sites (red) flank exon 6 of the βPIX gene, and αMHC-Cre drives excision. (B) Western blot confirming loss of βPIX. CBB: Coomassie Brilliant Blue staining of the gel after transfer to membrane. (C) Immunohistochemistry with an antibody generated to the exon 6 encoded peptide of βPIX shows striated patterning in fl/fl controls and its loss in fl/flxCre cardiomyocytes. Scale bar, 25 µm. (D) Representative H&E staining from βPIX fl/fl control compared to βPIX fl/flxCre hearts at 2 months of age. Scale bar, 50 µm. (E) Representative Picrosirius red staining in βPIX fl/fl×Cre cardiac sections compared to βPIX fl/fl controls at 2 months of age. Scale bar, 50 µm.(F) Heart weight/body weight (HW/BW) is unchanged. (G) Lung weight/body weight (LW/BW) is unchanged Echocardiography at 2 months shows a mild decrease in left ventricular chamber size (diameter) in systole (H) and in diastole (I) with preserved fractional shortening (J).

At 2 months of age, βPIX fl/flxCre mice displayed essentially normal cardiac physiology compared to βPIX fl/fl controls. Heart weight to body weight (Fig. 4F) and lung weight to body weight ratios (Fig. 4G) were unchanged. Echocardiography revealed modest decreases in left ventricular internal diameter during both systole (Fig. 4I) and diastole (Fig. 4J), consistent with early compensatory cardiac remodeling in a pre-disease state. Despite these structural changes, systolic function, measured by fractional shortening, remained preserved (Fig. 4H). Together, these findings identify the 2-month time point as a pre-cardiomyopathy stage, providing a foundation for subsequent experiments examining primary and secondary effects of disease progression.

At 8 months of age βPIX fl/flxCre mice exhibited features characteristic of dilated cardiomyopathy, accompanied by premature mortality occurring between 8 and 12 months (Fig. 5A). H&E staining of βPIX fl/fl control and βPIX fl/fl×Cre hearts at 8 months revealed a modest increase in inflammation, evidenced by elevated cellular density in the interstitial spaces (Fig. 5B). Notably, Picrosirius Red staining demonstrated a dramatic increase in cardiac fibrosis (Fig. 5C). Heart weight to body weight ratios were significantly increased (Fig. 5D), while lung weight–to–body weight ratios remained unchanged (Fig. 5E). Echocardiography revealed marked ventricular dilation, with significant increases in left ventricular internal diameter during both systole (Fig. 5F) and diastole (Fig. 5G), accompanied by a dramatic reduction in fractional shortening (Fig. 5H).

**Figure 5:**
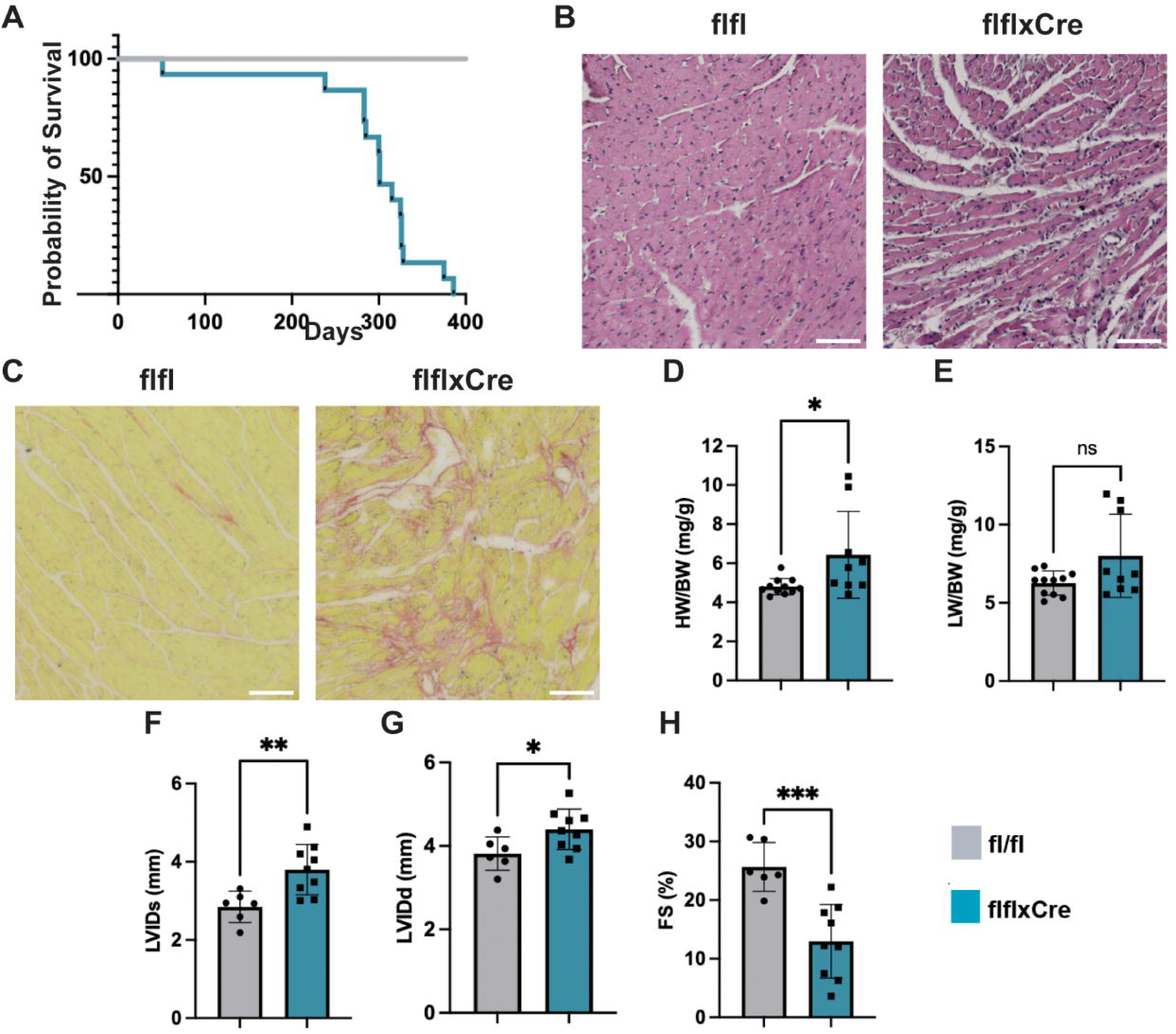
At 8 months of age βPIX fl/flxCre knockout mice display dilated cardiomyopathy with premature mortality. (A) Kaplan–Meier survival analysis showing onset of mortality in βPIX fl/flxCre mice beginning ∼8 months, with βPIX fl/fl controls exhibiting normal survival through 12 months (fl/fl n=10, fl/flxCre n=12). (B) Representative H&E staining from βPIX fl/flxCre compared to βPIX fl/fl control hearts at 8 months of age. Scale bar, 50 μm. (C) Representative image of picrosirius red staining in βPIX fl/fl×Cre cardiac sections and βPIX fl/fl controls at 8 months of age. Scale bar, 50 μm. (D) Increased heart weight normalized to body weight (HW/BW) in fl/flxCre. (E) No change in lung weight normalized to body weight (LW/BW). Echocardiography demonstrates ventricular dilation with increased left ventricular internal diameter in systole (F) and in diastole (G) and reduced fractional shortening (H).

Accompanied by characteristic changes in cardiac efficiency measured by echocardiography and gravimetric analysis, βPIX fl/flxCre mice display significant defects in cardiomyocyte ultrastructure. At 2 months, prior to cardiomyopathy, intercalated disk (ID) architecture was normal (Fig. 6A). However, by 8 months, coinciding with our observation of dilated cardiomyopathy, transmission electron microscopy (EM) revealed a dramatic increase in the amplitude of the characteristic wavy pattern between adjoining cardiomyocytes (Fig. 6B). This was quantified as the ratio of contour length to chord length (Fig. 6C,D). Further inspection of EM images revealed additional abnormalities at the intercalated disk, including large gaps where thin filaments at the end of a myofibril would normally connect to the ID (Fig. 6E). Moreover, detached membrane loops, presumably fragments broken off from IDs, were consistently observed in multiple βPIX fl/flxCre mice at 8 months of age (Fig. 6F).

**Figure 6:**
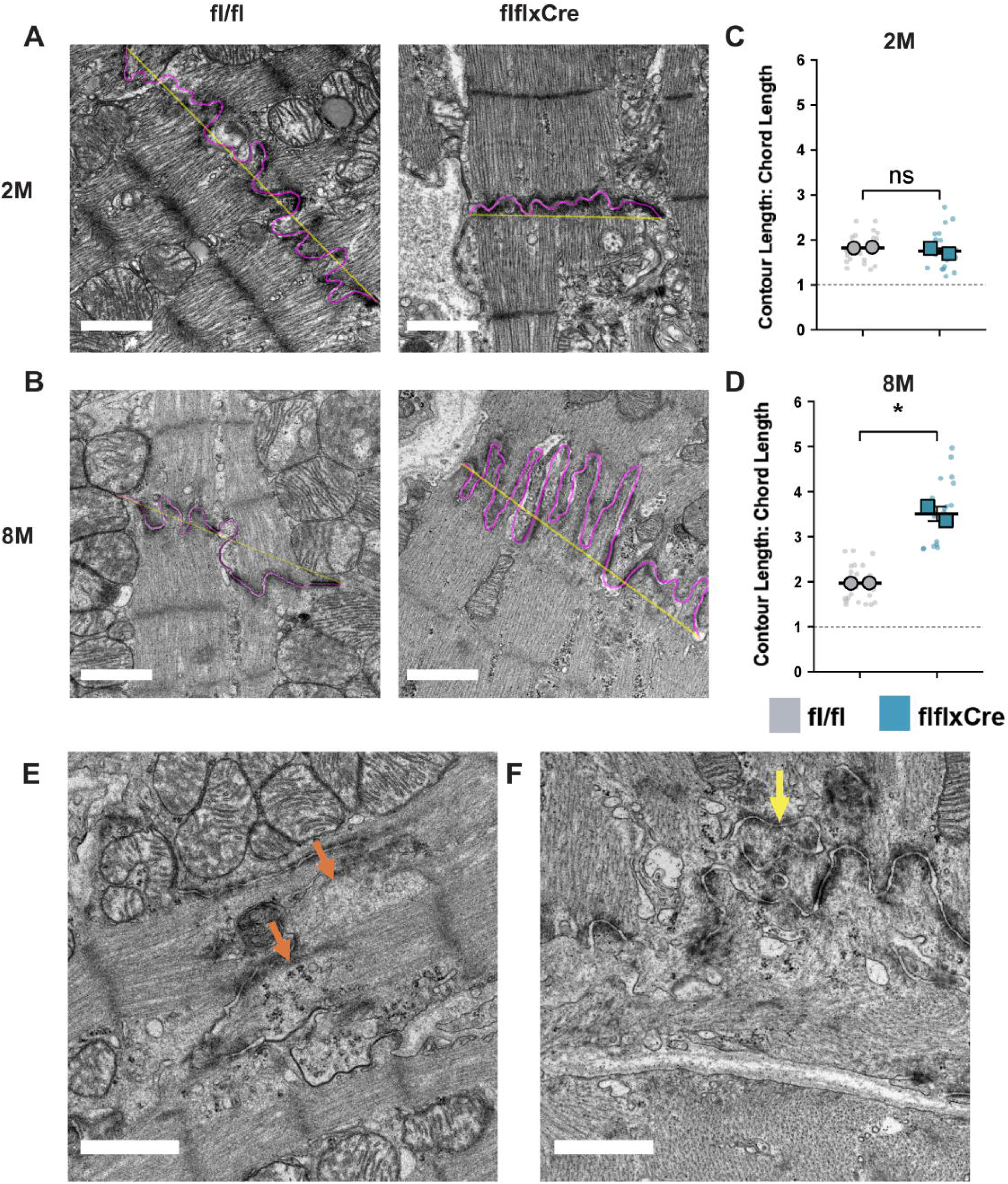
Intercalated disc ultrastructure is perturbed in 8-month βPIX fl/flxCre hearts. Intercalated disc ultrastructure is perturbed in 8-month βPIX fl/fl×Cre hearts. Transmission electron micrographs of murine myocardium. (A) At 2 months, intercalated disc (ID) ultrastructure appears normal. (B) By 8 months, coincident with dilated cardiomyopathy, IDs display increased convolution (“amplitude”), illustrated by the longer contour length (pink) relative to the straight point-to-point chord length (yellow). (C, D) Quantification of the contour-to-chord length ratio at 2 and 8 months, respectively. Small dots are individual IDs; large symbols are animal means (circles, fl/fl; squares, fl/fl×Cre); black bars show the mean ± SEM of the animal means. The dotted line marks a ratio of 1, in which there would be no difference between the contour and chord lengths. The ratio is unchanged at 2 months (p = 0.35) and increased at 8 months (p = 0.010). The contour-to-chord ratios of all IDs measured in each animal were averaged, and the animal means were compared between genotypes by two-tailed Student’s t test, so that the animal is the unit of replication (n = 2 animals per genotype per age; 44 IDs at 2 months and 46 at 8 months). ns, not significant; *p < 0.05. (E) At 8 months, fl/fl×Cre cardiomyocytes show gaps between terminal myofibrils and their expected ID attachment points (orange arrows). (F) Detached, circular ID fragments are also observed at 8 months (yellow arrow). Scale bars, 1 µm.

### Cardiomyocyte-specific deletion of βPIX drives progressive transcriptomic dysregulation culminating in fibrosis and ECM remodeling

RNA sequencing revealed progressive transcriptomic dysregulation from 2 months to 8 months (Supp. Fig. 3A). At 2 months, transcriptomic changes were minimal, with cytoskeleton in muscle cells as the only significantly enriched pathway and ECM-receptor interaction trending upward, suggesting that preceding overt disease, there are changes in the cytoskeleton (including the myofibrils) and in adhesion of cardiomyocyts to ECM (Supp. Fig. 3B). By 8 months, broad pathway dysregulation emerged across categories observed in other cardiac diseases, including immune activation, fibrosis, and cardiomyopathy-associated pathways. Cytoskeleton in muscle cells and ECM-receptor interaction remained the most highly enriched, reinforcing the ECM/IAC/cytoskeletal axis as a primary driver of disease progression (Supp. Fig. 3C). In regards to PIX signaling, PAK1 and PAK3, the known outputs of the pathway^30^, were significantly upregulated at 8 months, which may reflect a compensatory response to reduced βPIX-mediated activation (Supp. Fig. 3D). Consistent with the fibrotic remodeling observed by Picrosirius Red staining at 8 months (Fig 5C), we identified broad upregulation of ECM and fibrosis-associated genes, including collagens (COL1A1, COL3A1, COL8A2, COL9A2, COL12A1), matricellular proteins (POSTN, THBS4, FN1), and TGF-β ligands (TGFB2, TGFB3) (Supp. Fig. 3E). Finally, coordinated upregulation of secreted Wnt antagonists, SFRP2, DKK3, SOST, and FRZB, suggests suppression of canonical Wnt signaling, which may reflect a maladaptive response to progressive ECM remodeling (Supp. Fig. 4F)^31,32,33^. These findings delineate two transcriptional phases of cardiomyocyte-specific βPIX knockout disease progression: an early disruption of cytoskeletal and adhesion programs preceding phenotypic onset, followed by a broad remodeling response that mirrors the fibrotic and contractile failure observed at 8 months.

### Cardiomyocyte-specific deletion of βPIX does not alter IAC transcript or protein levels at 2 or 8 months

Loss of PIX-1 in *C. elegans* muscle disrupts IAC assembly, raising the question of whether cardiomyocyte-specific βPIX knockout might similarly affect IAC composition in the mammalian heart. Before addressing this, we first asked whether cardiomyocyte-specific deletion of βPIX alters the expression of IAC components at the transcript or protein level. To this end, we performed RNA sequencing and western blot analysis on control and βPIX fl/flxCre cardiac lysates at 2 and 8 months of age. Filtering for canonical IAC proteins expressed at the cardiac costamere, we found no significant differences in transcript levels of of Integrin β1 (ITGB1), melusin (ITGB1BP2), Integrin α7 (ITGA7), Integrin α5 (ITGA5), FAK (PTK2), vinculin (VCL), talin-2 (TLN2), talin-1 (TLN1), paxillin (PXN), Kindlin-2 (FERMT2), β-parvin (PARVB), α-parvin (PARVA), PINCH-2 (LIMS2), PINCH-1 (LIMS1), or ILK between genotypes at 2 or 8 months of age (Fig. 7A). βPIX itself (Arhgef7) showed a significant reduction in expression, confirming effective cardiomyocyte-specific knockdown and demonstrating that transcript-level changes are detectable in whole heart lysates despite the cell type-restricted nature of the model (Fig. 7A)

**Figure 7:**
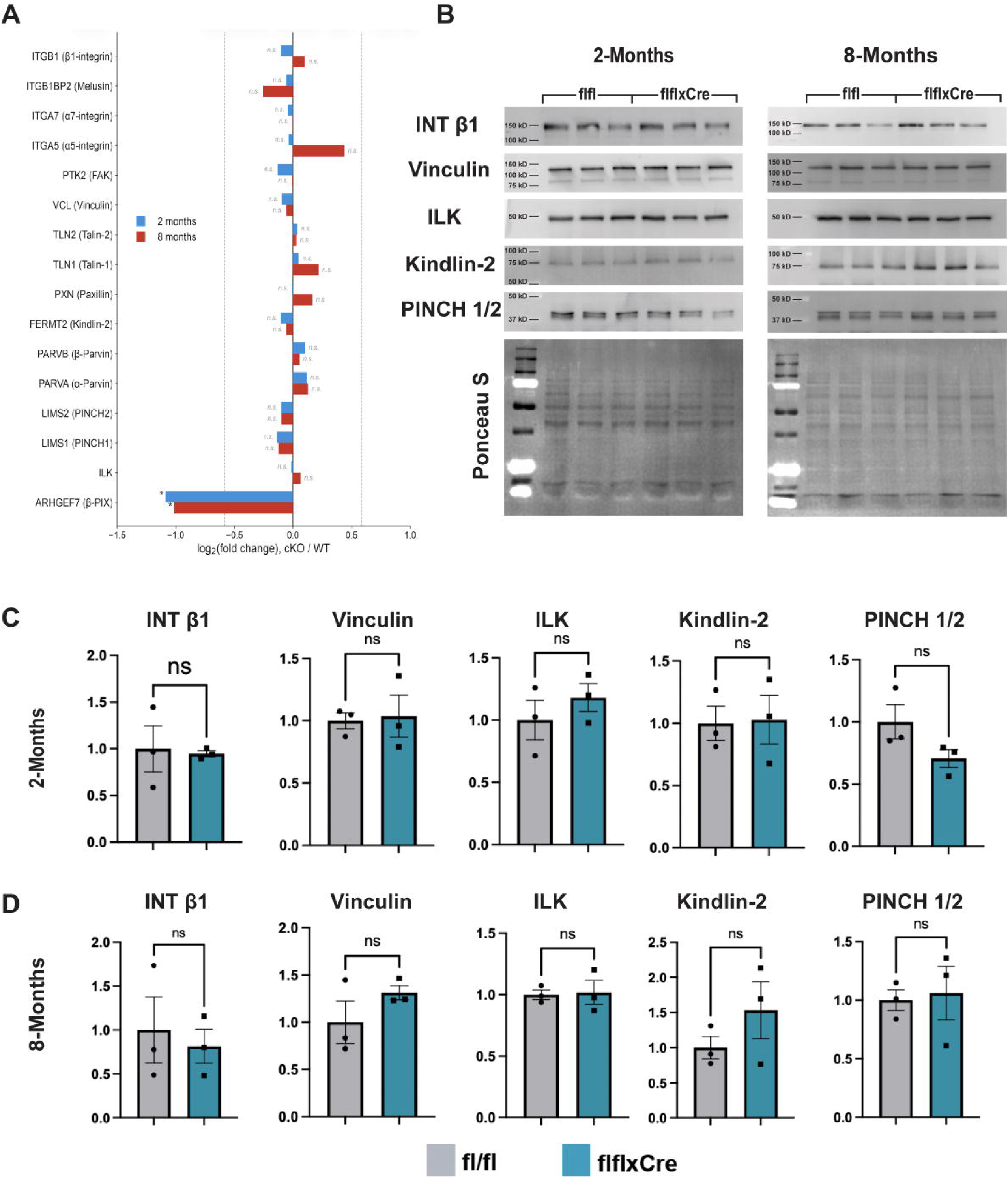
Expression of components of the integrin-adhesion complex (IAC) are unchanged in βPIX fl/flxCre at 2 and 8 months of age at both the mRNA and protein levels. Integrin adhesion complex scaffold proteins are maintained at the mRNA and protein level in βPIX fl/flxCre cardiomyocytes across disease progression. (A) RNA sequencing on full heart lysates showed no difference in transcript levels of canonical costamere proteins at 2 or 8 months of age. Representative western blots for integrin β1, vinculin, ILK, PINCH1/2, and kindlin-2 at (B) 2 months and 8 months (n = 3 per genotype per time point). Band density quantification (normalized to Ponceau stain, supp fig. 2) shows no significant differences between the protein levels at 2 months (C) or at 8 months (D). Density measurements were made with ImageLab.

For protein-level analysis, we evaluated integrin β1, vinculin, ILK, Kindlin-2, PINCH-1, and PINCH-2, in total heart lysates at two months and eight months (Fig. 7B) by western blot. Because PINCH-1 and PINCH-2 migrate at similar molecular weights, both bands were quantified together. After normalization to Ponceau S staining, no significant differences in protein expression were observed at either two months (Fig. 7C) or eight months (Fig. 7D). Together, the preservation of IAC transcript and protein levels points to a signaling and/or protein trafficking defect as the mechanistic basis of cardiomyopathy in βPIX fl/flxCre hearts, rather than altered expression of IAC components.

### Cardiomyocyte-specific deletion of βPIX reduces ILK enrichment at costameres as early as 2 months of age

We evaluated IAC protein localization in βPIX fl/flxCre cardiomyocytes by confocal immunofluorescence microscopy. Measuring IAC components specifically at costameres proved technically challenging because costameres and Z-disks share the same striated pattern, despite their distinct locations, molecular composition and functional roles. This spatial relationship is illustrated in the cardiomyocyte model (Fig. 3K). Costameres are restricted to the periphery of the cardiomyocyte, where they anchor the cell to the extracellular matrix, whereas Z-disks are present throughout the cross-sectional area of the cell. As a result, costameric staining is most apparent only when the section and confocal plane pass through the upper or lower surface of the cardiomyocyte.

To address this, sections were co-stained for ILK and the established costameric marker vinculin^34^. Vinculin binds talin at the costamere and is not known to interact directly with the ILK-PINCH-Parvin-Kindlin-2 (IPPK) complex, so it serves as an independent marker of costamere position. Images were acquired, and regions with clear, regular vinculin striations were selected to confirm imaging at the costameric plane. Lines were drawn along these regions on the vinculin channel, blind to the ILK channel, and the same path was then applied to the ILK channel (dashed lines, Fig. 8A, B). For each line, we located the vinculin peaks and measured ILK at each peak and halfway between neighboring peaks (Fig. 8C, D). From these, we calculated an ILK enrichment index, (P − M)/(P + M), in which P is the mean ILK intensity at the vinculin peaks and M is the mean ILK intensity halfway between peaks; thus, this index is 0 when ILK is evenly distributed along the line and increases as ILK becomes concentrated at costameres. Because each line is normalized to itself, the index is not affected by differences in overall staining intensity between sections.

**Figure 8.**
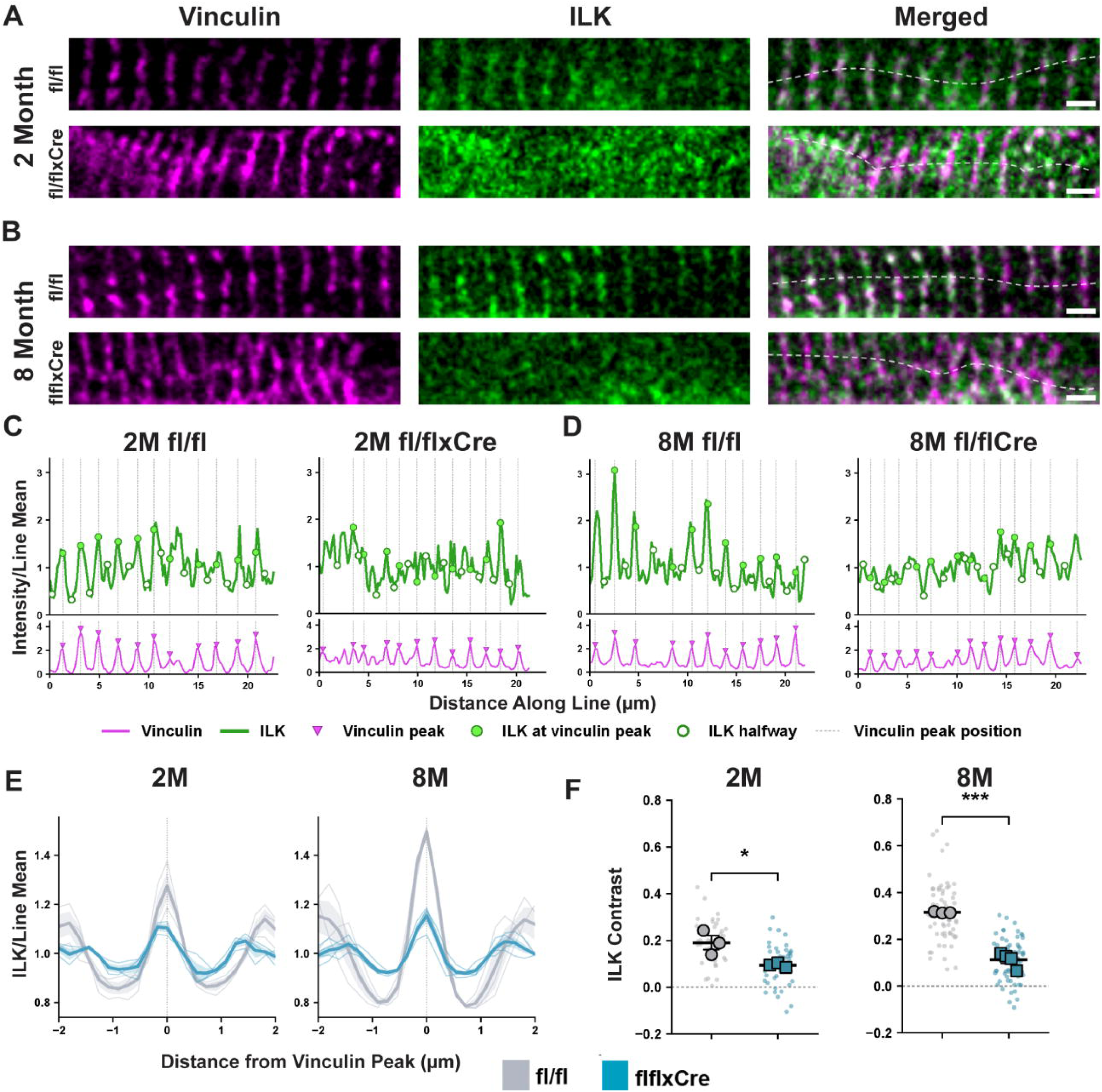
Loss of βPIX reduces ILK enrichment at costameres in cardiomyocytes. (A, B) Representative confocal images of heart sections from fl/fl and βPIX fl/flxCre mice at 2 months (A) and 8 months (B), stained for vinculin (magenta) and ILK (green). The dashed line in each merged image shows the path of the line scan in C and D. Display settings are identical across genotypes, and all quantification was done on unprocessed data. Scale bars, 2 µm. (C, D) Line scans along the lines shown in A and B, at 2 months (C) and 8 months (D). Each channel is normalized to its mean intensity along the whole line. Dotted vertical lines mark vinculin peaks. Filled green circles show ILK at each vinculin peak, and open green circles show ILK halfway between neighboring peaks. In fl/fl cardiomyocytes, ILK peaks line up with vinculin. In fl/flxCre cardiomyocytes, this pattern is loses intensity. (E) Average ILK profile ±2 µm around every vinculin peak at 2 months and 8 months. ILK intensity was normalized to its mean along each line, and the profiles of all lines from each animal were averaged to give one profile per animal. Thin lines are individual animals, the thick line is the mean of animals, and the shaded band is SEM. (F) ILK enrichment at costameres, measured for each line as the ILK contrast index (P − M) / (P + M). P is the mean ILK intensity at vinculin peaks, and M is the mean ILK intensity halfway between neighboring peaks. The index is 0 when ILK is evenly distributed along the line and increases as ILK becomes concentrated at costameres. Because the difference is divided by the sum, the index is not affected by differences in overall ILK brightness between images. Small dots are individual line scans (2M: 37 fl/fl, 49 fl/flxCre; 8M: 65 fl/fl, 85 fl/flxCre). Large symbols are animal means (mean of all lines from that animal; circles fl/fl, squares fl/flxCre). Black bars show mean ± SEM of animal means. Genotypes were compared by two-tailed Student’s t test on animal means, so the animal is the unit of replication (2M: n = 3 fl/fl and 3 fl/flxCre animals, p = 0.034; 8M: n = 3 fl/fl and 4 fl/flxCre animals, p = 0.00015). *p < 0.05; ***p < 0.001.

In βPIX fl/fl cardiomyocytes, ILK formed a striated pattern that lined up with vinculin, whereas in βPIX fl/flxCre cardiomyocytes vinculin kept its striated pattern and ILK was diffuse (Fig. 8A-D). Averaging the ILK signal around every vinculin peak showed a clear ILK peak at the costamere in controls that was strongly reduced in βPIX fl/flxCre cardiomyocytes (Fig. 8E). The ILK enrichment index was reduced by about 50% at 2 months (0.190 vs 0.094, p = 0.034) and by about 64% at 8 months (0.315 vs 0.113, p = 0.00015) (Fig. 8F). In contrast, vinculin contrast was not significantly altered between genotypes at either age (Supp. Fig. 6). Notably, ILK contrast in βPIX fl/fl cardiomyocytes was higher at 8 months than at 2 months (0.315 vs 0.190), whereas in βPIX fl/flxCre cardiomyocytes it remained low at both ages (0.113 vs 0.094) (Fig. 8E, F). This suggests that ILK continues to accumulate at costameres as the heart matures, and that this accumulation does not occur without βPIX. Critically, the loss of ILK at costameres at 2 months, a timepoint preceding detectable changes in cardiac morphology or function, suggests that changes in IAC composition are primary events in βPIX fl/flxCre disease progression rather than a secondary consequence of cardiomyopathy. This finding recapitulates the mislocalization of PAT-4 (ILK) at the muscle cell boundary (one costamere ortholog) observed upon loss of PIX-1 (βPIX) in nematode muscle^6^.

## DISCUSSION

Our findings reveal a previously unrecognized role for the PIX pathway in maintaining the structural integrity of integrin adhesion complexes. Cardiomyocyte-specific deletion of βPIX leads to the development of dilated cardiomyopathy by 8 months of age, accompanied by disruptions in intercalated disk ultrastructure, consistent with defects reported in other examples of human dilated cardiomyopathy^35^. That the same functional requirement of Pix spans across species is illustrated by our finding that heart-specific knockdown of the ortholog of the Pix gene in Drosophila (dPix1) also results in a dilated cardiomyopathy (Fig. 2).

We uncovered a conserved, cross-species relationship between the PIX signaling pathway and integrin adhesion complex organization. In *C. elegans* the loss of PIX-1, the ortholog of βPIX, results in lack of assembly or maintenance of core IAC components, including PAT-4 (integrin-linked kinase; ILK) and UNC-112 (kindlin), at the muscle cell boundary^6^, where normally integrin adhesion complexes reside. These observations prompted us to examine whether βPIX loss similarly disrupts IAC organization at the analogous anchoring structure in cardiomyocytes, the costamere.

In βPIX fl/flxCre cardiomyocytes, ILK remains in register with vinculin-positive costameres but is markedly less enriched at them (Fig. 8; ILK enrichment index 0.12 versus 0.31 in controls; peak-to-interpeak ratio approximately 1.3 versus 2.0). The reduced level of ILK at costameres does not seem to arise from decreased expression of ILK at either the transcriptional or protein level (Fig. 7; Supp. Fig. 4). Thus, the reduced level of ILK at costameres likely indicates less stability of ILK at these sites. This mirrors the defect reported for PAT-4 (ILK) in *pix-1* mutants in *C. elegans*^6^. Our βPIX KO results are also consistent with our *C. elegans* studies6 which demonstrate that in muscle, PIX activates Rac, which activates PAK, which in some unknown way promotes the assembly or stability of IAC components (including ILK).

ILK serves as a central scaffolding protein within the ILK–PINCH–α-parvin–kindlin-2 (IPPK) complex, binding each component but not β-integrin^36,4^. Notably, ILK has been implicated in cardiac disease, as cardiomyocyte-specific ablation of ILK in mice results in either dilated cardiomyopathy^19^ or arrhythmogenic cardiomyopathy^37^. Missense mutations in ILK also result in dilated^38^ and arrhythmogenic^39^ cardiomyopathy in humans.

The intercalated disc has abnormal morphology coincident with the detection of cardiomyopathy. At 8 months, the intercalated discs of βPIX fl/flxCre hearts show increased convolution, gaps between terminal myofibrils and their expected attachment points, and what appear to be detached disc fragments (Fig. 6); at 2 months disc architecture appears normal. This defect is consistent with βPIX and N-cadherin co-localizing to IDs (Fig. 3C). However, because the ID structural alterations only appear at 8 months, we cannot exclude the possibility that the defect is a consequence of dilated cardiomyopathy rather than a direct consequence of decreased βPIX signaling. Interestingly, one report of 13 patients with non-familial DCM of undetermined origin showed that these patients have IDs with less waviness (i.e. reduced contour length to chord length ratios) compared to controls^40^. Thus, our finding that βPIX deletion results in DCM with increased waviness, is unique. We can speculate that the increased waviness means more contact area and thus a stronger attachment of adjacent cells to compensate for less attachment of the cardiomyocytes to the ECM via weaker costameres.

Because our KO mouse was generated using the promoter for the αMHC gene to drive Cre, and thus, the βPIX gene has only been deleted from the perinatal period onwards, our phenotype likely indicates a role for βPIX in maintenance rather than initial assembly of costameres and intercalated discs. Thus, we propose a model (Fig. 9) in which normally, βPIX activates Rac1 to activate PAK kinases, which through phosphorylation of unknown substrates, promotes the maintenance of costameres. Loss of βPIX beginning at the perinatal period results in reduced activation of Rac, subsequently reduced PAK activity and in some unknown way, less localization of ILK to costameres, and a less functional costamere. This implies that in contracting cardiomyocytes, costameres are continually being turned over, and must be replenished, via activation of PAK through βPIX. Ultimately, somehow reduction of ILK and perhaps other components of the costamere, together with a defect at intercalated disks results in ventricular dilation that we observe by 8 months.

**Figure 9.**
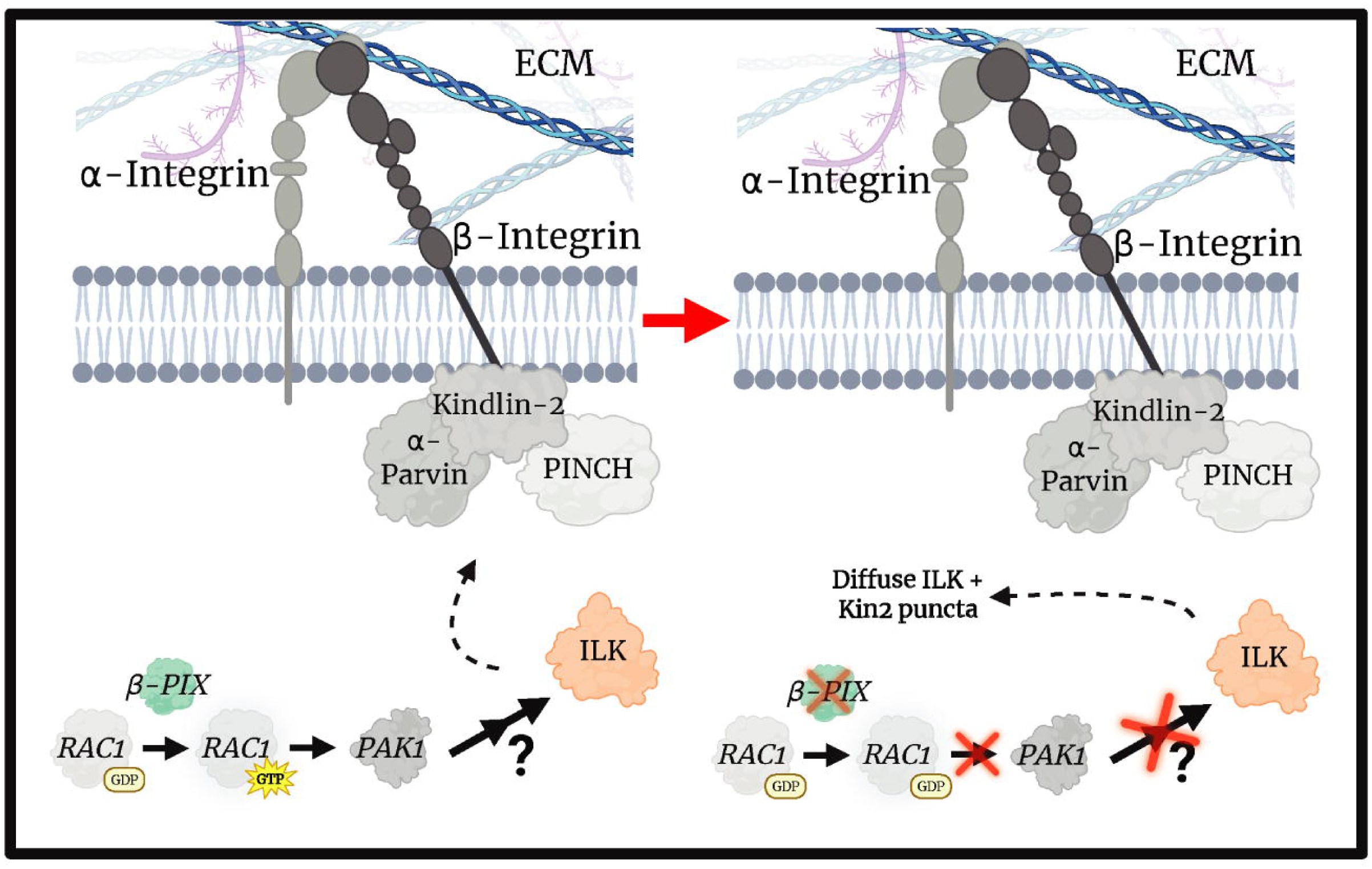
Proposed model for βPIX-dependent regulation of integrin adhesion complex assembly in cardiomyocytes. (A) In βPIX fl/fl control murine cardiomyocytes, integrin adhesion complex (IAC) assembly is initiated by binding of kindlin-2 to the cytoplasmic tail of β-integrin. βPIX-mediated activation of Rac1 activates PAK which by phosphorylation of unknown substrates promotes recruitment of integrin-linked kinase (ILK) together with associated IPP components (PINCH and α-parvin) to the assembling integrin adhesion complexes and attachment to the peripheral myofibrils at the level of Z-disks. (B) In βPIX fl/flxCre cardiomyocytes, loss of βPIX results in lack of activated Rac1, subsequently reduced PAK activity and in some unknown way, diffuse cytoplasmic localization of ILK at 2 months and 8 months.

It is important to note that recent studies have framed the βPIX–Rac1 axis as a negative regulator of integrin adhesion complex maturation^4,41^. However, these conclusions have largely been drawn from highly dynamic, motile cell types, such as HFF-1 fibroblasts, which stand in contrast to the relatively stable, non-motile cardiomyocytes examined in our study, and of our previous *C. elegans* muscle studies^6^. How βPIX leads to ILK recruitment remains unknown, although the known output of the PIX pathway, activation of PAK kinases, implies that phosphorylation is somehow involved. More broadly, our results identify βPIX as a maintenance factor for the cardiomyocyte adhesion machinery and suggest that the stability of the costamere, rather than the abundance of its components, is a point of vulnerability in dilated cardiomyopathy.

## METHODS

### Fly strains and genetics

The following strains were used in this study: wild type strain Canton S, and *dpix* RNAi (Bloomington stock number 32947 TRiP HMS00741), *tinC*-GAL4 (Lo and Frasch 2001), *tinC*-GFP; *tinC*-GAL4 (gift from Michael Wolfe lab) and *Mhc*-GAL4 (BDSC 55133), *mid*-GAL4 (Bhat lab). Flies were grown on cornmeal food, and standard genetics were used to obtain mutant homozygotes and RNAi embryos, larvae and adults.

### GFP imaging of fruitfly heart using tincGFP reporter

The adult fruitfly of genotype tinC-GFP/+; tinC-GAL4/+ and tinC-GFP/+; tinC-GAL4/UAS-dpix RNAi were anesthetized using fly nap, immobilized on double sided sticky tape with wings taped outward and imaged for tinC-GFP reporter from the dorsal side using a Zeiss fluorescent stereomicroscope at similar exposure and zoom settings.

### Animals

The cardiomyocyte specific knockout Arhgef7 (βPIX) mouse line was derived from the Arhgef7tm1a(EUCOMM)Wtsi strain (EMMA ID: EM:06377), obtained from the EUCOMM initiative at the Wellcome Trust Sanger Institute. The targeting strategy employed homologous recombination in JM8A3.N1 C57BL/6N embryonic stem cells to insert loxP sites flanking exon 6 of Arhgef7, along with a lacZ/neomycin reporter cassette flanked by FRT sites. Archived sperm was obtained from the EMMA repository (Vienna, Austria) and in vitro fertilization was performed onto a C57BL/6N background by the Emory Mouse Transgenic and Gene Targeting Core (NAME). To generate the conditional allele, tm1a mice were crossed with a Flp recombinase-expressing strain (B6.129S4-Gt(ROSA)26Sor^tm2(FLP*)Sor/J; JAX #012930) to excise the reporter cassette, leaving loxP sites flanking exon 6 (βPIXfl/fl). Cardiomyocyte-specific βPIX knockout mice were generated by crossing βPIX fl/fl animals with transgenic mice expressing Cre recombinase under the control of the α-myosin heavy chain 6 (αMHC6) promoter (B6.FVB-Tg(Myh6-cre)2182Mds/J; JAX #011038) βPIXfl/fl; Cre⁻ littermates were used as controls. Both male and female mice were included in the study. Experimental analyses were conducted at 2–3 months and 8–9 months of age. For tissue collection, mice were anesthetized with isoflurane and euthanized via cervical dislocation. Mice were housed in a temperature and humidity controlled facility under a 12 hour light/dark cycle, with ad libitum access to standard rodent chow and water. All animal procedures were approved by the Institutional Animal Care and Use Committee at Emory University (Protocol 201700174) and performed in accordance with the NIH Guide for the Care and Use of Laboratory Animals.

### Histology

Hearts were fixed in 10% formalin and paraffin-embedded. Sections (6 µm) were cut, deparaffinized, and rehydrated through a graded ethanol series. For morphological assessments, sections were stained with hematoxylin and eosin (H&E). For fibrosis assessment, rehydrated sections were stained with Picro-Sirius Red for one hour. All slides were digitally scanned using a Zeiss Axioscan 7 whole-slide scanner with a 20× objective.

### Electron Microscopy

Samples of mouse heart were fixed in 2.5% glutaraldehyde in 0.1M cacodylate, pH 7.4 overnight in refrigerator and transferred to fresh fixative (same) and held overnight in the refrigerator. The samples were washed twice in 0.1M cacodylate buffer then post fixed in 1% osmium tetroxide in 0.1M cacodylate for 1 hour at room temperature. All subsequent steps are at room temperature. The samples were washed in de-ionized water for 10 minutes twice then dehydrated in an ascending ethanol series of 15-minute steps of 25%, 50%, 70%, 95%, 100%, 100%, followed by two changes in propylene oxide (PPO). The samples were infiltrated with mixtures of PPO and increasing Eponate12^™^ epoxy resin (Ted Pella, Inc.) with steps of a minimum of 4 hours each, starting with 1:1, then 1:2, then two changes of 100% resin. The samples were embedded in fresh resin in labeled Beem^™^ capsules and polymerized at 60°C for 3 days. Thick (∼500 to 700 nm) sections were cut, using a Leica^™^ Ultracut 6 ultramicrotome and glass knives, and collected onto glass slides and stained with 1% Toluidine Blue O. Thin (∼70 to 80 nm) sections of selected blocks were cut, using a Leica^™^ Ultracut 6 ultramicrotome and a Diatome^™^ diamond knife, collected onto 200 mesh copper grids (Electron Microscopy Sciences) and post stained with 5% Uranyl Acetate (aq) and Reynold’s Lead Stain. The stained sections were imaged with a JEOL^™^ JEM-1400 LaB_6_ transmission electron microscope at 80kV and magnifications of 800X, 1,000X, 5,000X, and 15,000X. The images were collected using a Gatan^™^ CCD digital camera with 2K X 2K resolution.

### RNA sequencing and analysis

Total RNA was extracted from cardiac tissue using the miRNeasy Mini Kit (Qiagen, 217084) and quantified by NanoDrop spectrophotometry (Thermo Fisher Scientific). RNA integrity was assessed using a 2100 Bioanalyzer (Agilent Technologies) at the Emory Integrated Genomics Core. Poly(A)-selected RNA-seq libraries were prepared using the NEBNext Ultra II RNA Library Prep Kit (New England Biolabs). Sequencing was performed by Discovery Life Sciences (Huntsville, AL), generating 100-bp paired-end reads at a depth of 50 million reads per sample. RNA-seq analysis was conducted using Partek Flow software (v11.0; Illumina). Reads were aligned to the mouse reference genome (GRCm38/mm10) with STAR (Spliced Transcripts Alignment to a Reference)^42^ in Partek Flow, and gene-level counts were generated with the Partek Expectation/Maximization model. Differential expression between βPIX fl/fl control and βPIX fl/flxCre hearts was assessed with DESeq2^43^ (negative-binomial Wald test, median-of-ratios normalization), analyzed separately at each age. Genes were considered differentially expressed at an FDR-adjusted p-value < 0.05 (Benjamini-Hochberg) and absolute fold change ≥ 1.5. Pathway enrichment was assessed by gene set enrichment analysis (GSEA) on genes preranked by the DESeq2 Wald statistic, tested against the MSigDB Hallmark [and KEGG, GO Biological Process, and Reactome] collections; pathways were considered significantly enriched at an FDR q-value < 0.05^44^.

### Generation of antibodies to the 30 residue portion of βPIX encoded by exon 6

Rabbit polyclonal antibodies were generated to the 30 residues of βPIX encoded by exon 6. The coding sequence of this reigon was generated by having synthesized both strands of the cDNA as follows:

Bexon6X-plus:

GATCCAAGCCCGTGTCACCCAAATCAGGGACCTTGAAGAGCCCTCCCAAAGGGTTCGATACGACTGCCATCAACAAGAGCTATTACAACGTGC

Bexon6X-minus:

TCGAGCACGTTGTAATAGCTCTTGTTGATGGCAGTCGTATCGAACCCTTTGGGAGGGCTCTTCAAGGTCCCTGATTTGGGTGACACGGGCTTG

The two long oligonucleotides were then annealed together, resulting in a cDNA fragment with cohesive ends of BamHI at the 5’ end and XhoI at the 3’ end. The resulting DNA fragment was cloned into vectors pGEX-KK1 and pMAL-KK1 using the BamHI and XhoI sites, to express glutathione-S-transerase (GST) and maltose binding protein (MBP) fusion proteins in E. coli strain Rosetta 2 (DE3)(Millipore Corporation, cat. no. 71397-4). Protein expression and purification was carried out essentially as described in Matsunaga et al. (2024)^45^. GST-βPIXex6 was shipped to Pocono Rabbit Farmn and Laboratory Inc. (Canadensis, PA) as the antigen for generation of polyclonals in 2 rabbits. The resulting antibodies were affinity-purified essentially as described (Matsunaga et al. 2024)^45^ using MBP-βPIXex6 coupled to a mixture of Affigel 10 and 15 (Bio-Rad Laboratories, cat. nos. 1536099 and 1536051. For the immunostaining shown in Fig. 2 and Supplementary Fig. 1, the antibodies were used at 1:500 dilution.

### Immunofluorescence staining and imaging of heart sections

Murine hearts were isolated, embedded in optimal cutting temperature (OCT) compound, and cut into 8 µm sections on a cryostat. Sections were stored at −80 °C until staining. Sections were fixed and immunostained as described by Blondelle et al. (2019), following advice from Dr. Stephan Lange (Aarhus University, Denmark). Briefly, sections were fixed in −20 °C acetone for 5 min, rehydrated in 1X PBS for 5 min, and permeabilized with 0.1% Triton X-100 in PBS for 5 min. Sections were blocked in 1% BSA and 10% goat serum for 2 h at 4 °C and incubated with primary antibodies overnight at 4 °C. After washing with 1X PBS, sections were incubated with fluorophore-conjugated secondary antibodies for 1 h at room temperature in the dark, washed again with 1X PBS, and mounted with ProLong Gold (Invitrogen).

βPIX and ARHGAP localization images were acquired on a Zeiss LSM 510 confocal microscope with a 63x oil-immersion objective. All other images were acquired at the Emory Integrated Cellular Imaging Core. βPIX knockout validation images (Fig. 4C) were acquired on a Nikon A1R HD25 confocal microscope with a 60x oil-immersion objective. ILK and vinculin images (Fig. 8) were acquired on a Leica STELLARIS 8 confocal microscope (DMi8 stand) with an HC PL APO 63x oil-immersion objective. Z-stacks were collected at a pixel size of 0.18 µm and a z-step of 0.30 µm, using the same acquisition settings for both genotypes. ILK was detected with an Alexa Fluor 488 secondary antibody and vinculin with an Alexa Fluor 594 secondary antibody. Primary antibodies were: βPIX (rabbit polyclonal; Protein Tech, 14092-1-AP; 1:200) and a βPIX antibody generated in the Benian laboratory (See above; 1:200); ARHGAP32 (Rabbit polyclonal; Protein Tech, 15024-1-AP; 1:200); ILK (rabbit monoclonal, clone 4G9; Cell Signaling Technology, 3856; 1:100); vinculin (mouse monoclonal, clone 7F9; Invitrogen, 14-9777-82; 1:100); VE-cadherin/CD144 (rat monoclonal, clone eBioBV13; Invitrogen, 14-1441-82; 1:200); sarcomeric α-actinin (mouse monoclonal, clone EA-53; Sigma-Aldrich, A7811; 1:500); and N-cadherin (mouse monoclonal, clone 13A9; Santa Cruz Biotechnology, sc-59987; 1:200).

### Line-scan analysis of ILK at costameres

Because costameres and Z-disks share the same striated spacing, we used vinculin as an independent marker of costamere position. Costameres are found only at the cell surface, so for each field we went through the original z-stack on the vinculin channel. We selected cardiomyocytes, and the z-plane within each, that showed strong, regular vinculin striations, which confirmed that the plane passed through the costameric surface of the cell. In Fiji, lines were drawn along these cells on the vinculin channel, blind to the ILK channel, as segmented lines with spline fitting (line width 3 pixels). Each line was drawn along the long axis of the cardiomyocyte so that it crossed each vinculin striation perpendicularly. The same line was then applied to the ILK channel in the same z-plane, and intensity profiles for both channels were exported with Plot Profile. In total, 236 lines from 81 fields across 13 animals were analyzed (2 months: 37 lines from 3 fl/fl animals and 49 lines from 3 fl/flxCre animals; 8 months: 65 lines from 3 fl/fl animals and 85 lines from 4 fl/flxCre animals).

Profiles were analyzed with a custom Python script (NumPy, SciPy, pandas), with all parameters set before the analysis was run. For each line, vinculin peaks were found on a lightly smoothed copy of the vinculin profile (Gaussian, sigma = 0.7 pixels). Peaks had to be at least 1.2 µm apart and stand out by at least 15% of the vinculin intensity range. The smoothing was used only to locate peaks, and all intensity values were taken from the raw profiles. ILK intensity was then read at each vinculin peak (P) and at the point halfway between each pair of neighboring peaks (M). The first and last peaks of each line were excluded from P. No background subtraction was applied. ILK enrichment at costameres was expressed as an ILK enrichment index, (P − M)/(P + M). The index is 0 when ILK is evenly distributed along the line and increases as ILK becomes concentrated at costameres. Because each line is normalized to itself, the index is not affected by differences in overall staining intensity between sections. Vinculin contrast was calculated the same way from the vinculin profile.

For the average profiles, each channel was divided by its mean intensity along the line. A window of ±2 µm was taken around every vinculin peak with enough line on both sides, and the windows were averaged for each line. The profiles of all lines from each animal were then averaged to give one profile per animal.

### Echocardiography

Transthoracic echocardiography was conducted as previously described. Briefly, mice were anesthetized with 1.5% isoflurane, while maintaining body temperature at 37 °C. Imaging was performed on a Vevo 3100 system (VisualSonics) equipped with an MS-250 probe (Emory University’s Pediatric Animal Physiology Core). M-mode recordings were obtained in the parasternal short-axis plane. Measurements were analyzed using VevoLab software and included left ventricular internal diameters during diastole (LVID,d) and systole (LVID,s), ventricular volumes at diastole (V,d) and systole (V,s), stroke volume (SV), fractional shortening (FS), and ejection fraction (EF).

### Immunoblotting

For Western blot experiments, whole-heart lysates were prepared in radioimmunoprecipitation assay (RIPA) buffer [there are many RIPA buffers, so please give the actual concentrations and ingredients] supplemented with 2.4 mg/mL nicotinamide, 500 nM trichostatin A, and a mixture of protease and phosphatase inhibitors (Thermo Fisher Scientific). Protein samples were denatured and reduced in Laemmli buffer, separated by SDS-PAGE (10% gels), and transferred onto PVDF membranes. Membranes were probed with primary antibodies, followed by secondary detection, and signals were visualized using a ChemiDoc imaging system (Bio-Rad). Primary antibodies for immunoblotting were: βPIX (rabbit polyclonal; MilliporeSigma, 07-1450-I; 1:1000); ILK (rabbit monoclonal, clone 4G9; Cell Signaling Technology, 3856; 1:1000); vinculin (mouse monoclonal, clone 7F9; Invitrogen, 14-9777-82; 1:1000); PINCH1/2 (rabbit monoclonal, clone EP1944; Abcam, ab108609; 1:1000); integrin β1 (rabbit monoclonal, clone D6S1W; Cell Signaling Technology, 34971; 1:1000); and Kindlin-2 (mouse monoclonal, clone OTI9E4; Invitrogen, MA5-24937; 1:1000).

## ACKNOWLEDGEMENTS

The authors gratefully acknowledge support from the National Heart Lung and Blood Institute grant R01 HL160693 to G.M.B and J.Q.K. L.J.S. gratefully acknowledges support from a Ruth L. Kirschstein National Research Service Award (NRSA) Individual Predoctoral Fellowship, F31 HL182309. NG gratefully acknowledges support from an American Heart Association Predoctoral Fellowship 25PRE1372965 and an ARCS Foundation Fellowship. We thank Christopher Raymond at the Emory University Mouse Transgenic and Gene Targeting Core for his experise in generating the cardiomyocyte-specific knockout of βPIX. We thank Dr. Stephan Lange (Aarhus University, Denmark) for advice on immunostaining. We also thank Jeannette

Taylor at the Robert P. Apkarian Integrated Electron Microscopy Core (IEMC) at Emory University, for expert electron microscopy images. These images were collected on the JEOL JEM-1400, 120kV TEM supported by the NIH grant S10 RR025679. IEMC is supported by the Georgia Clinical & Translational Science Alliance of the NIH under award number UL1TR000454. This study was also supported by: (1) the Animal Physiology Core, which is subsidized by Emory University and Children’s Healthcare of Atlanta, and supported in-part by the Office of the Director of the National Institutes of Health under Award Number S10OD021748; and (2) the Emory Integrated Genomics Core (EIGC) shared resource of Winship Cancer Institute of Emory University and NIH/NCI under award number P30CA138292. Fig. 9 was created with the aid of BioRender (https://BioRender.com). Shoemaker, L. (2027) https://BioRender.com/2f8pq7i.

---

**Supp. Fig. 1. βPIX localizes to costameres, intercalated disks and Z-disks in cardiomyocytes and to endothelial cells of blood vessels.** Full-field images of βPIX localization in the murine heart. Heart sections from fl/fl mice at 2 months co-stained for βPIX (green) and (A) vinculin (costameres), (B) α-actinin (Z-disks), (C) N-cadherin (intercalated discs) or (D) VE-cadherin (endothelium) (magenta). Insets show the boxed regions enlarged. Arrows mark costameres (A), Z-disks (B) and an intercalated disc (C). The box in D outlines a blood vessel. Scale bars, 20 µm.

**Supp. Fig. 2. Full-field images of ARHGAP32 localization in cardiomyocytes.** Heart sections from fl/fl mice at 2 months co-stained for ARHGAP32 (green) and (A) vinculin (costameres), (B) α-actinin (Z-disks) or (C) N-cadherin (intercalated discs) (magenta). Insets show the boxed regions enlarged. Arrows mark costameres (A), Z-disks (B) and an intercalated disc (C). Scale bars, 20 µm.

**Supp. Fig. 3. Loss of striated** β**PIX signal in** β**PIX fl/flxCre cardiomyocytes.** Immunohistochemistry was performed with a custom rabbit anti-βPIX antibody generated against the exon 6 encoded segment of βPIX, the floxed region in βPIX fl/flxCre animals. White arrows indicate striated βPIX signal in βPIX fl/fl control cardiomyocytes and its absence in βPIX fl/flxCre cardiomyocytes. Scale bar, 25 µm.

**Supp. Fig. 4.** βPIX fl/flxCre hearts show transcriptomic remodeling characteristic of the failing heart. Bulk RNA-seq of whole hearts from βPIX fl/flxCre mice and βPIX fl/fl littermate controls at 2 months (pre-symptomatic; blue) and 8 months (overt DCM; red); differential expression by DESeq2. In gene-level panels (B to E) asterisks denote padj < 0.05 (Benjamini-Hochberg) and |log FC| > 0.585 (1.5-fold); n.s. = not significant; n = 6 to 7 hearts per genotype per timepoint. (A) Preranked GSEA of MSigDB Hallmark sets, genes ranked by the signed DESeq2 Wald statistic (positive NES = up in fl/flxCre; asterisks, FDR q < 0.05), showing coordinated suppression of oxidative metabolism (OXPHOS, fatty-acid metabolism, adipogenesis) and progressive activation of fibrotic/matrix (Hallmark EMT) and inflammatory (IFN-γ, TNFα via NF-κB, complement) programs, with a mixed proliferation signature (E2F and G2-M suppressed at 2 months, induced by 8 months). (B) Knockout validation: Arhgef7 (βPIX) is downregulated at both ages, confirming cardiomyocyte-specific deletion, while the paralog Arhgef6 (αPIX) is unchanged. (C) Group I PAKs Pak1 and Pak3, the βPIX-coupled effectors downstream of Rac1/Cdc42, are upregulated at 8 months, consistent with dysregulation of βPIX/Rac1/Cdc42 signaling. (D) Fetal/stress program: Acta1 (α-skeletal actin), Myh7 (β-MHC), Nppa (ANP), and Myc are significantly induced at 8 months (Acta1 and Myc already at 2 months), with Ankrd1 (CARP) and the reciprocal decrease of the adult isoform Myh6 (α-MHC) trending in the same direction (n.s.), consistent with the adult-to-fetal myosin switch. (E) ECM/fibrosis genes (Col1a1, Col3a1, Postn, Ccn2/CTGF, Cthrc1, Comp, Fmod) are strongly upregulated at 8 months but flat at 2 months, reflecting late-onset fibrosis. (F) Temporal concordance: gene-level log FC at 2 versus 8 months for all tested genes (gray); genes significant (padj < 0.05) at both ages (n = 95, purple) are tightly correlated (r = 0.93, p < 10□□□) and 99% concordant in direction, indicating a program established early that intensifies with age.

**Supp Fig. 5. Ponceau S staining the entire blots used to determine the levels of the various IAC proteins shown in Figure 7B**. (A-E) show the blots from the 2 and 9 months timepoints, probed with antibodies to the indicated proteins ((A) INT β1, (B) vinculin, (C) ILK, (D) kindlin-2, and (E) PINCH1/2).

**Supp. Fig. 6. The vinculin enrichment index at costameres is preserved in fl/flxCre cardiomyocytes.** Average vinculin profile ±2 µm around every vinculin peak at 2 months and 8 months, from the same line scans used for ILK in Figure 8. Vinculin intensity was normalized to its mean along each line. The profiles of all lines from each animal were averaged to give one profile per animal. Thin lines are individual animals, the thick line is the mean of animals, and the shaded band is SEM (2M: n = 3 fl/fl and 3 fl/flxCre animals; 8M: n = 3 fl/fl and 4 fl/flxCre animals).

