## Supplementary figures and images for "Cardiomyocyte-specific loss of function for βPIX results in the mislocalization of ILK and dilated cardiomyopathy"

### Supp. Fig. 1

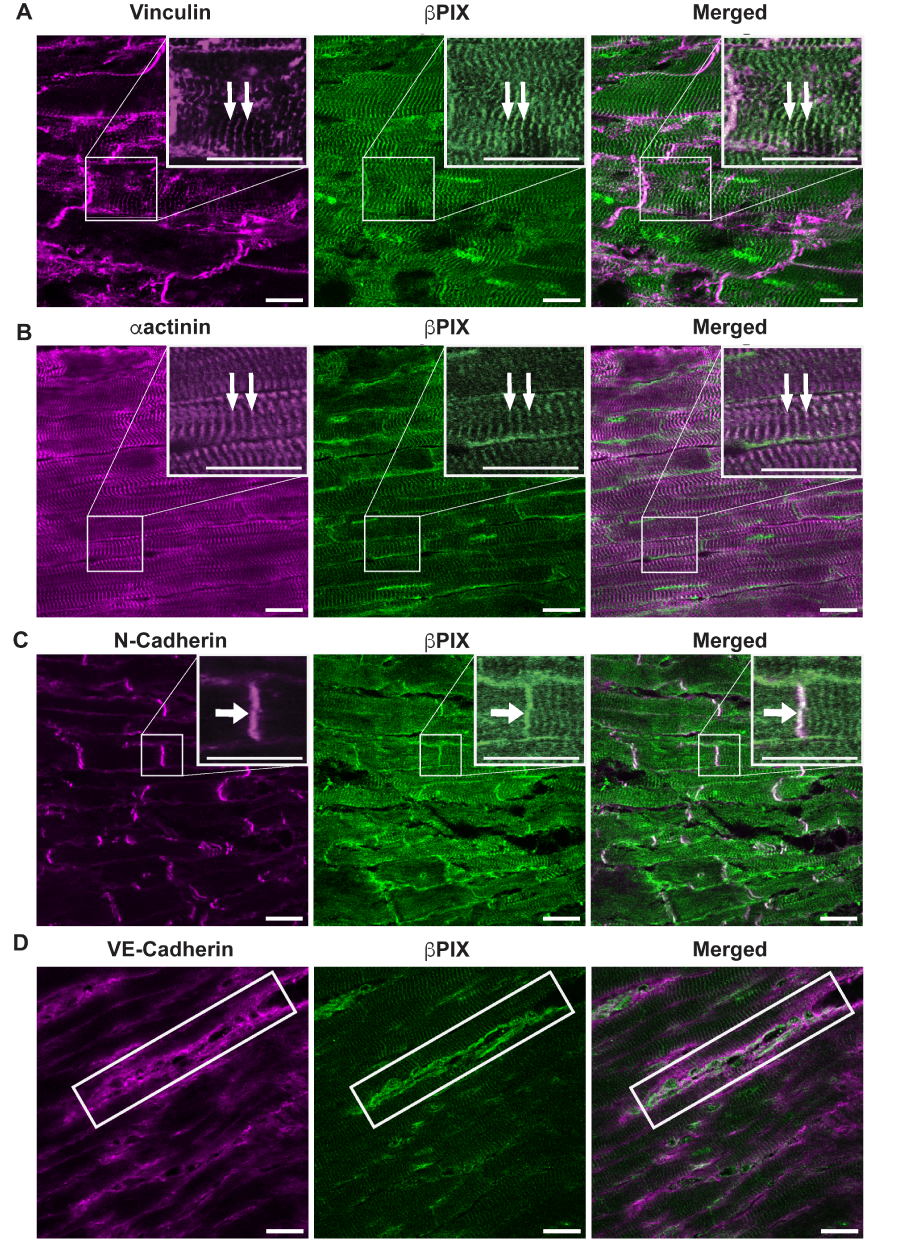

### Supp. Fig. 2

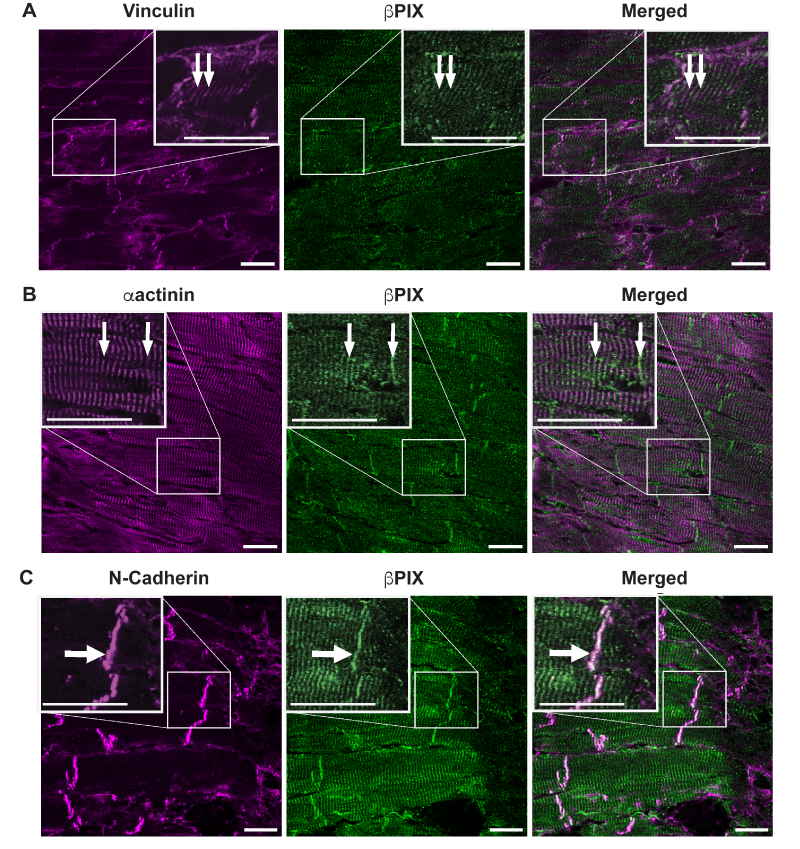

### Supp. Fig. 3

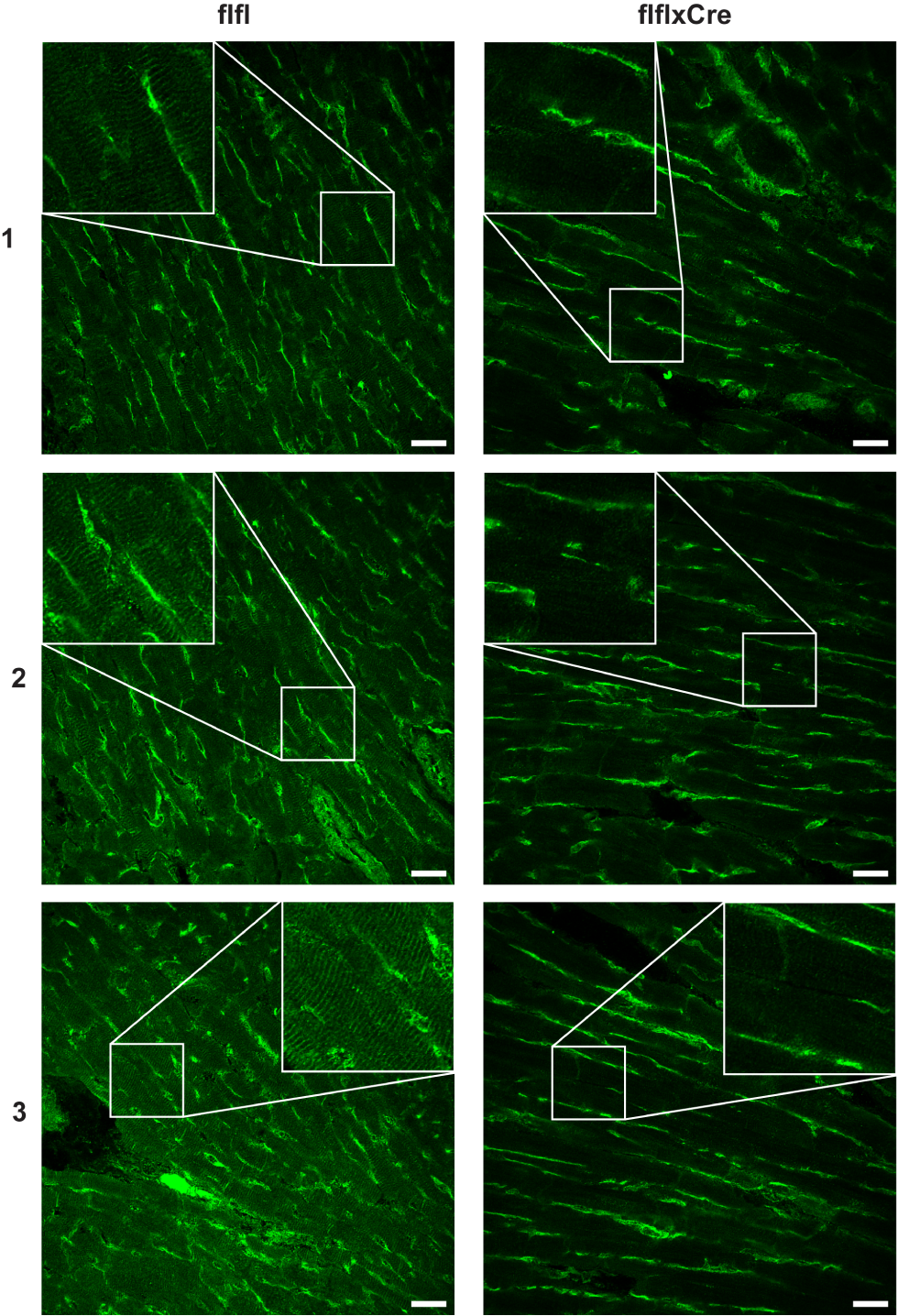

### Supp. Fig. 4

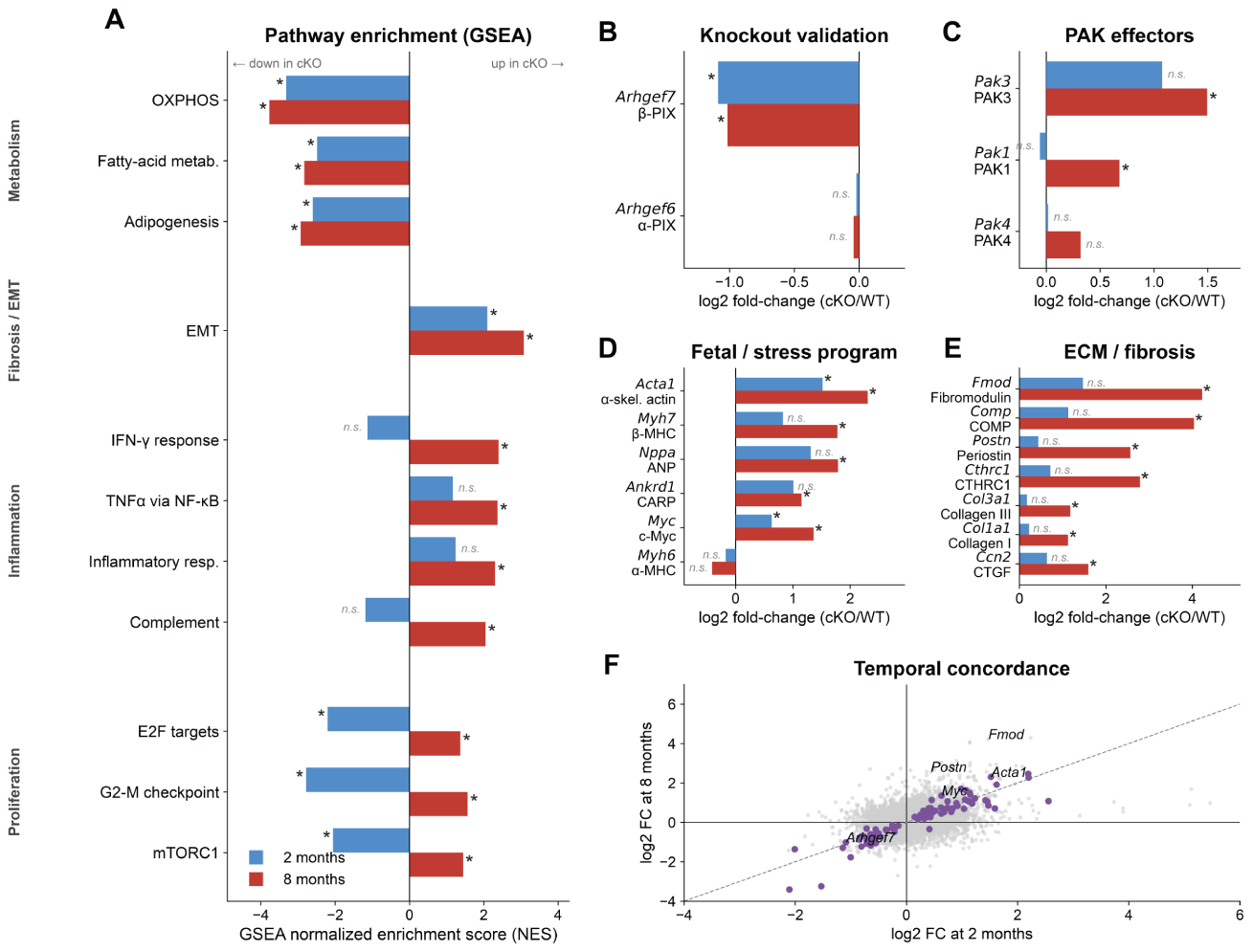

### Supp. Fig. 5

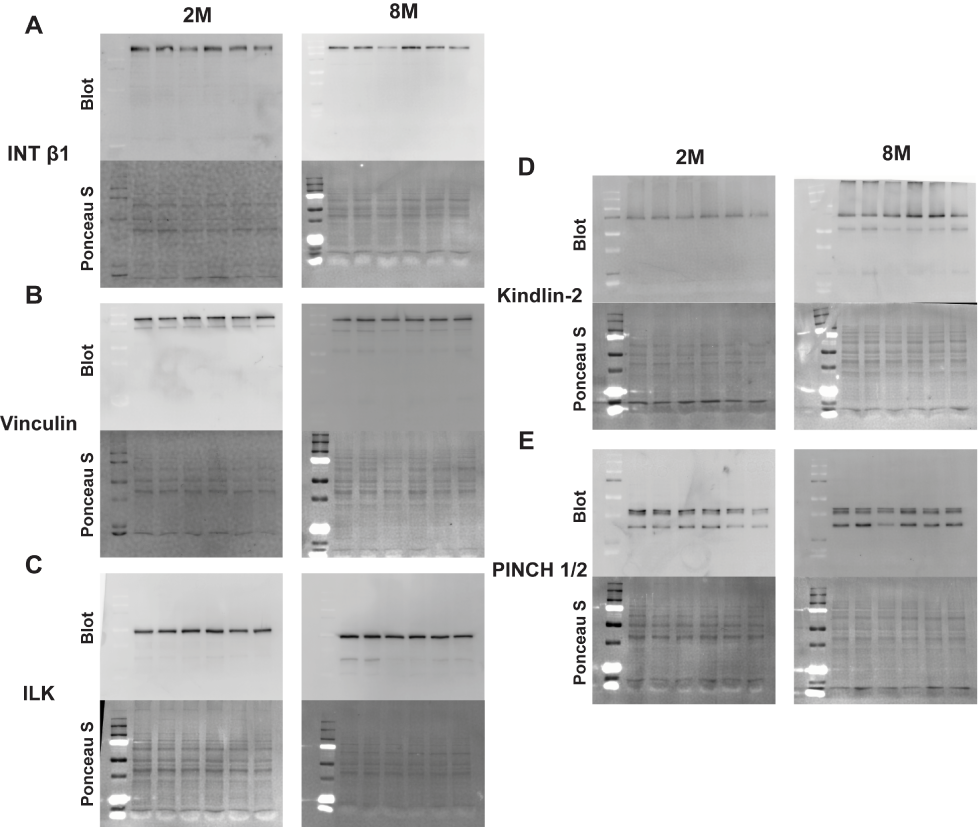

### Supp. Fig. 6

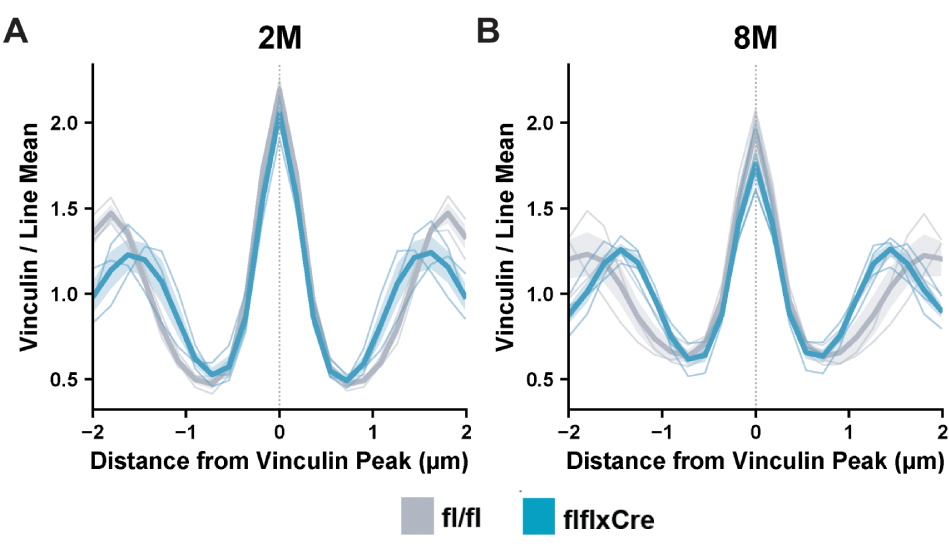
